# Translation Stress Tolerance Shapes Haematopoietic Stem Cell Clonal Fitness

**DOI:** 10.64898/2026.12.09.772397

**Authors:** Juan Rubio-Lara, Hiromitsu Harimoto, Myriam L. R. Haltalli, Iwo Kucinski, Oscar Beechey-Newman, David G. Kent, Melania Barile, Nicola K. Wilson, Berthold Gottgens

## Abstract

Molecular heterogeneity within the haematopoietic stem cell (HSC) compartment is well-documented, yet how baseline transcriptomic states dictate clonal fitness under physiological stress remains obscure. Here, we couple single-cell transcriptomics with longitudinal clonal barcoding in a matched-pair split-culture system to trace clonal HSC trajectories under chronic, sublethal translation elongation stress. Although growth and differentiation remain largely unchanged at population level under translation stress, high-resolution clonal tracking reveals a striking divergence into Translation Stress Tolerant (TST) and Translation Stress Affected (TSA) clones, the latter exhibiting either accelerated or delayed differentiation compared to their matched control counterparts. Molecular profiling shows that this previously unrecognised TSA/TST dichotomy represents a lineage-transcendent axis of resilience that operates independently of classical stemness or dormancy signatures. We further demonstrate that this translation resilience program is evolutionarily conserved across mouse and human primary haematopoiesis, and that the TST state is enriched in pre-leukemic stem cells. Together, our findings identify tolerance of translation stress as a fundamental determinant of clonal behaviour, uncovering a molecular axis where physiological stress adaptation intersects with malignant transformation.

**Highlights:**

- Clonal tracking reveals divergent stem cell responses to translation stress
- Translation stress divides blood stem cells into tolerant and affected clones
- Stress resilience acts independently of classic stemness or dormancy
- Translation stress tolerance is conserved and enriched in pre-leukaemia

**eTOC:** Rubio-Lara et al. reveal that translation stress stratifies haematopoietic stem cell clones into distinct tolerant and affected categories. This lineage-independent resilience is distinct of classic stemness signatures, is evolutionarily conserved across mouse and human haematopoiesis, and is enriched in pre-leukaemic stem cells.

## Introduction

Haematopoietic stem cells (HSCs) sustain lifelong blood production by balancing self-renewal, differentiation and stress adaptation. Recent advances in single-cell technologies have highlighted the HSC compartment to be molecularly heterogeneous^1^. Increasingly refined definitions of stem cell state include transcriptional programs associated with quiescence, lineage bias, activation and self-renewal^2,3^. However, molecular state alone does not reliably predict long-term functional behaviour^4^. Cells with highly similar transcriptional profiles can contribute very differently to blood production over time, suggesting that critical determinants of HSC function remain undefined. Furthermore, a fundamental unresolved question is how baseline molecular heterogeneity shapes the capacity of individual HSCs to withstand environmental insults, and whether distinct HSC subsets mount uniform or highly divergent responses^5^. Therefore, while long-term clonal dominance is readily observed in retrospect, the immediate, cell-intrinsic mechanisms that dictate individual stem cell fitness under acute or chronic stress remain largely obscure.

Understanding the molecular drivers of HSC fitness necessitates an understanding of cellular states beyond a single timepoint snapshot measurement common to most studies^6,7^. Clonal persistence unfolds through repeated cell divisions^8^, differentiation decisions^9^ and response to environmental challenges^10^. Longitudinal tracking of stem cell clones under tightly controlled conditions is therefore essential. Recent advances in polyvinyl alcohol (PVA)-based expansion cultures fulfil this requirement by robustly maintaining functional long-term HSC (LT-HSC) activity ex vivo while supporting the ongoing production of downstream progeny^11,12^. Paired with expressible molecular barcodes such as the Lineage and RNA RecoverY (LARRY) system^13^, individual clones can be prospectively tracked over time^14^. Combining PVA cultures with LARRY effectively bridges the gap between single-cell genomics and functional clonal fate, coupling molecular cell states with downstream cell fates.

Apart from acute insults such as systemic infection or severe haemorrhage, everyday physiological wear and tear can also shape clonal fitness by shifting fundamental cellular processes out of their natural equilibrium^15,16,17,18^. Because translation integrates growth, metabolism, stress adaptation, and proteome maintenance, disruptions in translational capacity can profoundly alter HSC self-renewal and mature cell production^19,20^. Ribosome stress manifested through ribosome collisions during elongation, acts as a central mediator of this translational dysfunction. High collision loads commit cells to apoptosis, whereas low-to-intermediate levels activate adaptive surveillance pathways governing ribosome rescue, mRNA quality control, and the integrated stress response^21,22,23^. While some of the immediate signalling consequences have been mapped over minutes to hours, longer-term effects of a chronic, sublethal collision burden remain largely unknown^24,25^. Crucially, how chronic translation stress shapes long-term stem cell fate, and whether individual cell-to-cell variation governs the capacity to tolerate or succumb to this ongoing stress are yet to be studied.

Here we coupled single-cell transcriptomics with longitudinal clonal barcoding to track individual haematopoietic stem and progenitor cell (HSPC) trajectories ex vivo in the presence or absence of translation stress. We demonstrate that a chronic, sublethal collision burden permanently alters clonal fate, but this response is non-random, partitioning HSCs into translation stress-affected (TSA) clones displaying marked lineage plasticity, and translation stress-tolerant (TST) clones that maintain their baseline trajectory. We derive a gene signature distinct from classical stemness or stress signatures, which generalises to murine and human primary haematopoiesis, where the TST state is enriched in pre-leukaemic stem cells. Together, these findings highlight translation stress tolerance as a fundamental determinant of HSC behaviour, revealing a molecular axis where physiological stress adaptation intersects with malignant transformation.

## Results

### PVA-Expanded HSPCs Preserve Overall Transcriptional Identity Under Chronic Translational Stress

To characterise how heterogeneous HSPCs respond to perturbations, we established a highly reproducible, matched-pair split-culture system using PVA-based HSC expansion conditions^11,26^. Pools of index-sorted HSCs were expanded for 14 days, after which individual wells were divided into identical technical replicates, creating functionally and molecularly equivalent “sister cultures” for simultaneous assessment of control and stress conditions^26^. Thorough validation across four-way split cultures demonstrated exceptional convergence in surface marker phenotypes, single-cell transcriptomic profiles, and long-term in vivo multi-lineage engraftment 24 weeks post-transplantation. Effectively eliminating inter-well variability establishes the robust baseline required to track divergent responses to parallel perturbations across both population-level outputs and individual clonal trajectories.

To initiate PVA cultures, 1,000 sorted long-term HSCs (LT-HSCs; ESLAM) were plated per well and transduced with the LARRY library^13^, this yielded ∼150 barcoded HSC clones per well based on lentiviral transduction efficiency determined by flow cytometry for EGFP transgene expression (see STAR Methods). Following 14 days of expansion, barcoded cells were pooled and subsequently split into 20 parallel wells to establish a highly controlled, longitudinal split-culture system (Figure 1A). To trace clonal dynamics over time, six wells were harvested immediately as day 0 baselines, and nine were tracked across a 15-day time course spanning three conditions in triplicate: untreated control, and translational elongation inhibitors anisomycin, and emetine (see Figure S1A for titrations, and STAR Methods for experimental details). This layout enabled parallel sampling for single-cell RNA-sequencing (scRNA-seq) across days 4, 9, and 15, with five remaining wells held as reserves. Both anisomycin and emetine inhibit translation elongation, but target distinct ribosomal sites and steps of the elongation cycle: anisomycin occupies the A site of the 60S peptidyl transferase centre to block peptide bond formation, whereas emetine binds the 40S E site to block mRNA and tRNA translocation. To model chronic translational elongation stress, treatments were administered as 15-minute pulses every two to three days, each followed by complete media replacement. To ensure statistical power and reproducible clonal tracking, the entire multi-timepoint scRNA-seq experiment was conducted across three independent biological replicates, and additional independent experimental repeats analysed by high-parameter spectral flow cytometry (see Figures S1B-S1F).

**Figure 1.**
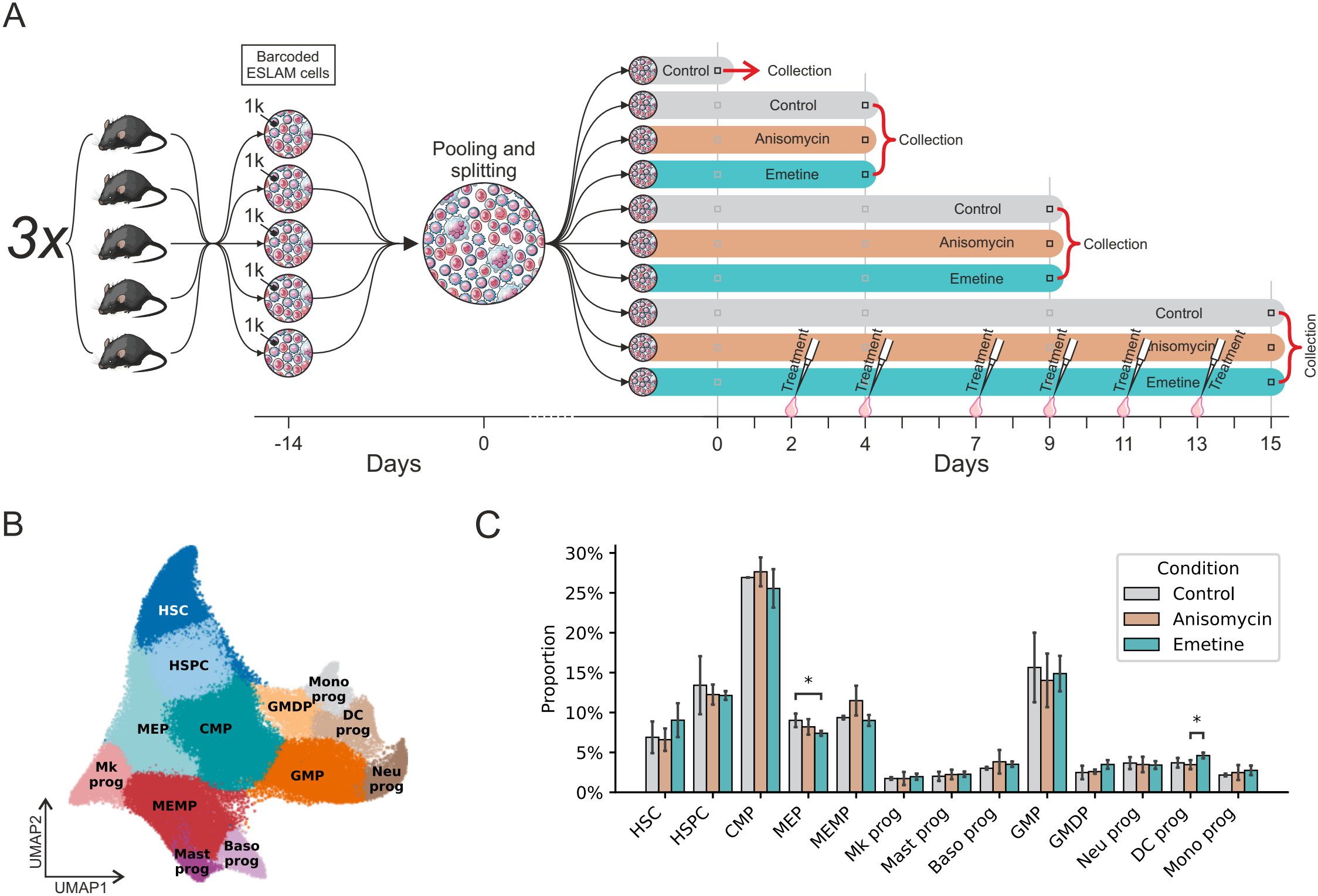
| PVA-Expanded HSPCs Preserve Overall Transcriptional Identity Under Chronic Translational Stress. A. Schematic representation of experimental design, cells were cultured using the split culture system. 1,000 LT-HSCs (ESLAM cells) were sorted into 5 individual wells (5,000 ESLAM cells in total) and infected with LARRY. Cultures were maintained for 14 days, upon which all 5 initial wells were pooled and subsequently split into 20 wells. 9 wells were used as matched-pair replicates - 3 control wells, 3 anisomycin (ANS) treated wells and 3 emetine (EME) treated wells. The remaining wells were taken as controls at day 0 and 15. Treatment with the corresponding inhibitor was performed for 15 minutes every 2-3 days, after which the media was changed. Control, ANS and EME wells were taken at 3 different time points during the culture, days 4, 9 and 15 post splits for scRNA-seq analysis. Three biological repeats were performed. B. Transcriptomic landscape of the combined samples across time. C. Proportions of the individual cellular populations at day 15. Error bars show the standard deviation of the 3 biological replicates (each replicate consisted of ESLAM HSCs pooled from 3-5 mice). Differences between conditions within each population were assessed by two-sided unpaired Student’s t-test. Only significant comparisons are shown; * p ≤ 0.05. HSC - Haematopoietic Stem Cells, HSPC - Haematopoietic Stem and Progenitor cells, MEP - Megakaryocytic-Erythroid Progenitors, CMP - Common Myeloid Progenitor, GMP - Granulocyte-Monocyte Progenitor, Mk prog - Megakaryocyte progenitor, MEMP - Megakaryocyte-Erythroid-Mast cell Progenitor, GMDP - Granulocyte, Monocyte and Dendritic cell Progenitor, DC prog - Dendritic Cell progenitor, Neu pro - Neutrophil progenitor, Mono prog - Monocyte progenitor, Mast prog - Mast cell progenitor, Baso prog - Basophil progenitor.

Following stringent quality control, scRNA-seq of the 15 processed wells yielded 198,845 high-quality transcriptomes, which we integrated into a single dimensionality-reduced manifold to visualise the haematopoietic differentiation landscape with distinct cell-type identities assigned via Leiden clustering and canonical marker gene expression (Figure 1B). Comparative computational analysis revealed broadly similar lineage output and cell-state abundances between treated and untreated conditions (Figure 1C), while spectral flow cytometry, with greater replicate numbers, identified subtle but significant shifts in cell populations (see Supplementary Fig. 1C-E). Moreover, cluster-by-cluster differential gene expression analysis revealed a maximum of only two differentially expressed genes per cluster, falling within the expected range of technical noise (Figure S1F). The sole discernible transcriptional shift was a broadly observed but rather modest elevation in mitochondrial read counts in both the anisomycin and emetine conditions relative to controls (Figure S1G). Together, these observations demonstrate that within PVA cultures, repeated sublethal pulses of translation elongation stress largely spare the broad transcriptional identity and haematopoietic lineage output. However, this bulk-level stability does not preclude underlying clonal dynamics, prompting us to evaluate responses at single-clone resolution.

### Unperturbed HSPC Clones Organise into Metaclones with Distinct Behaviours

To systematically dissect clonal behaviours within actively growing PVA cultures under steady-state culture conditions, we focused our initial analysis exclusively on the unperturbed control arm of the experiment. Using a computational pipeline developed in house to track LARRY lentiviral barcodes within this baseline single-cell dataset (see Methods), we bridged cellular output with temporal dynamics across our longitudinal sampling timeline (days 0, 4, 9, and 15). From over 109,000 single-cell transcriptomes, we successfully recovered barcodes for 82,615 cells, capturing 2,735 unique clones (Table S1). To rigorously map differentiation trajectories initiating from primitive HSPCs, we isolated a subset of 392 clones positioned exclusively within the HSC/HSPC compartment at day 0. Longitudinal tracking of these clones under steady-state conditions revealed distinct temporal persistence profiles, which ranged from transient clones restricted to early timepoints to highly persistent clones surviving across the entire 15-day course, accompanied by clone-size variations spanning two orders of magnitude (Figure 2A).

**Figure 2.**
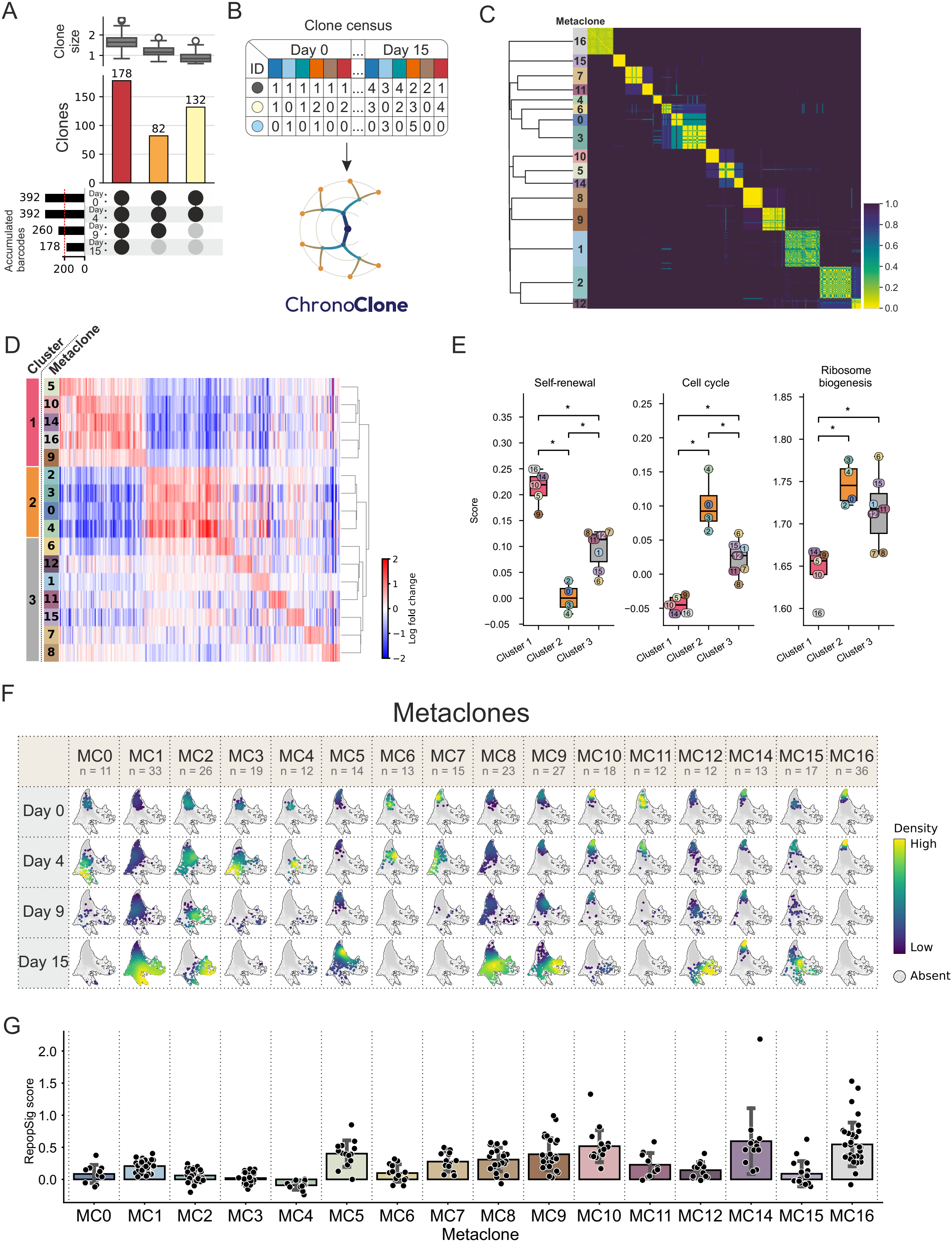
| Metaclones enable the identification of clonal behaviours that cannot be fully inferred from transcriptional snapshots alone. A. Upset plot visualising the temporal persistence of trackable clones across days 0, 4, 9, and 15 of culture. The main bar plot indicates the total number of clones identified for each temporal pattern (n = 178 for day 0–15; n = 82 for day 0–9; n = 132 for day 0–4). The top box plot displays clone sizes (log1p scale). B. ChronoClone^27^ is applied to the barcoded cell types defined in Figure 1B. C. Heatmap displaying filtered consensus clustering results from ChronoClone, illustrating the behavioural similarity and co-clustering stability of individual clones assigned to the defined metaclones. D. Heatmap showing the unsupervised clustering of the union of the top-50 differentially expressed genes (binary gene-presence matrix; Jaccard distance, Ward linkage) defining each metaclone in day 0 HSC/HSPC cells. Metaclones were separated into three clusters based on their transcriptional similarity. E. The three transcriptomically similar clusters were shown to be enriched for modules associated with self-renewal, cell cycle and ribosome biogenesis. F. Density UMAPs of clones. Columns represent individual metaclones and rows display timepoint-resolved distributions across days 0, 4, 9, and 15. G. Bar plots of average Repopulation Signature (RepopSig) scores for each metaclone at day 0. Individual dots represent the average score for single clones within each metaclone. Error bars indicate standard deviation.

Extracting biological information using a clone-by-clone approach is inherently limited by data sparsity. We therefore developed ChronoClone^27^, a computational pipeline designed to group individual clones based on their time-resolved differentiation profiles (Figure 2B). ChronoClone builds upon the concepts of our previously described CLADES algorithm^28^ but is tailored to the growth dynamics and physical boundaries of in vitro PVA expansion cultures. By combining consensus clustering with outlier filtering, ChronoClone resolved the heterogeneous HSC pool into 16 reproducible differentiation patterns (Figure 2C; see STAR Methods). Each pattern comprises more than 10 individual clones, forming a distinct group that we term “metaclone”. Rather than representing a continuous spectrum of uncoordinated behaviours, these 16 metaclones group into higher-order functional families, ranging from highly conservative, self-renewing to fast-differentiating lineage-committed clones. This structured organisation demonstrates that although homeostatic HSCs appear transcriptionally similar, individual clones follow recurrent differentiation trajectories that resolve into 16 distinct behavioural classes.

### Day 0 Transcriptional States Only Partially Predict Metaclone Trajectories

To determine whether distinct metaclone behaviour types are associated with distinct molecular programs at the earliest stem/progenitor stage, we performed differential expression analysis on day 0 HSC/HSPCs from the control arm stratified by their subsequent metaclone assignments. Robust transcriptional divergence distinguished the metaclones at baseline, with unsupervised clustering of the overlap of their top 50 ranked genes partitioning them into three principal transcriptional clusters (see STAR Methods, Figure 2D, Table S2A). Cluster 1 (MC5, MC9, MC10, MC14, MC16) was defined by canonical HSC self-renewal and identity regulators (Lmo2, Mllt3, Hlf, Pbx1, Mecom, Procr) alongside an active interferon/immune response signature (Ifitm1, Ifitm3, B2m, Socs2). Cluster 2 (MC0, MC2, MC3, and MC4) was stood out by expression of DNA-replication and cell-cycle machinery (Cdk6, Pola1, Rad51b, Rfc2, Npm1) while Clusters 2 and 3 (MC1, MC6, MC7, MC8, MC11, MC12 and MC15) were enriched for ribosomal protein genes and small nucleolar RNA host transcripts (Gas5, Snhg8). To validate these signatures at single-cell resolution, we quantified gene module activity across individual day 0 cells. This single-cell scoring confirmed a clear separation of function, demonstrating robust enrichment of self-renewal programs in Cluster 1, active proliferation in Cluster 2 and ribosome biogenesis in Clusters 2 and 3 (Figure 2E).

Of note, partitioning based on these initial HSPC transcriptional states only partially aligned with downstream metaclone behaviour, revealing a widespread uncoupling between baseline transcriptional states and long-term kinetic output. Visual mapping across the 15-day timecourse highlighted that metaclones sharing highly similar day 0 transcriptional programs ultimately adopted radically divergent fates, ranging from sustained HSC maintenance to rapid, complete maturation to specific differentiated lineages (Figure 2F). To further quantify this partial decoupling of transcriptional states and HSPC fate outcomes, we evaluated the day 0 cells using the in vivo-validated Repopulation Signature (RepopSig) score^2^. While metaclones characterised by sustained stem cell maintenance phenotypes (e.g., MC5, MC14, MC16) displayed elevated baseline RepopSig scores compared to rapidly differentiating clones, these static molecular metrics lacked the resolution to predict specific downstream kinetic trajectories or lineage outcomes (Figure 2G). Together, these findings demonstrate that while current state-of-the-art transcriptomic signatures successfully identify HSCs with high repopulation potential, they fail to capture the temporal dynamics, differentiation kinetics, and quantitative lineage outputs that define distinct clonal trajectories.

### Quantitative Clonal Tracking Defines Affected and Tolerant Clones Under Translation Stress

To determine how chronic translational stress shapes HSPC dynamics in PVA cultures at clonal resolution, we took advantage of our split culture experimental design to trace the fates of identical stem cell clones across control and treatment conditions (Figure 3A). Mapping the treated single-cell transcriptomes back onto the metaclone archetypes defined from the control arm of the experiment revealed highly heterogeneous stress responses (Figure S2A). Evaluating these behaviours at single-clone resolution allowed us to segregate clones into two fundamental functional categories based on their response to pulsed translation elongation inhibition: Translation Stress Affected (TSA) clones, which deviated significantly from their control trajectories, and Translation Stress Tolerant (TST) clones, which retained their homeostatic differentiation kinetics (Figures 3B-C and S2A). When evaluated at the metaclone level, we discovered that this susceptibility was not uniformly distributed, because some metaclones were predominantly comprised of TSA clones that underwent a profound behavioural shift, whereas other metaclones were highly enriched for resilient, unperturbed TST clones (MC0, MC2, and MC4).

**Figure 3.**
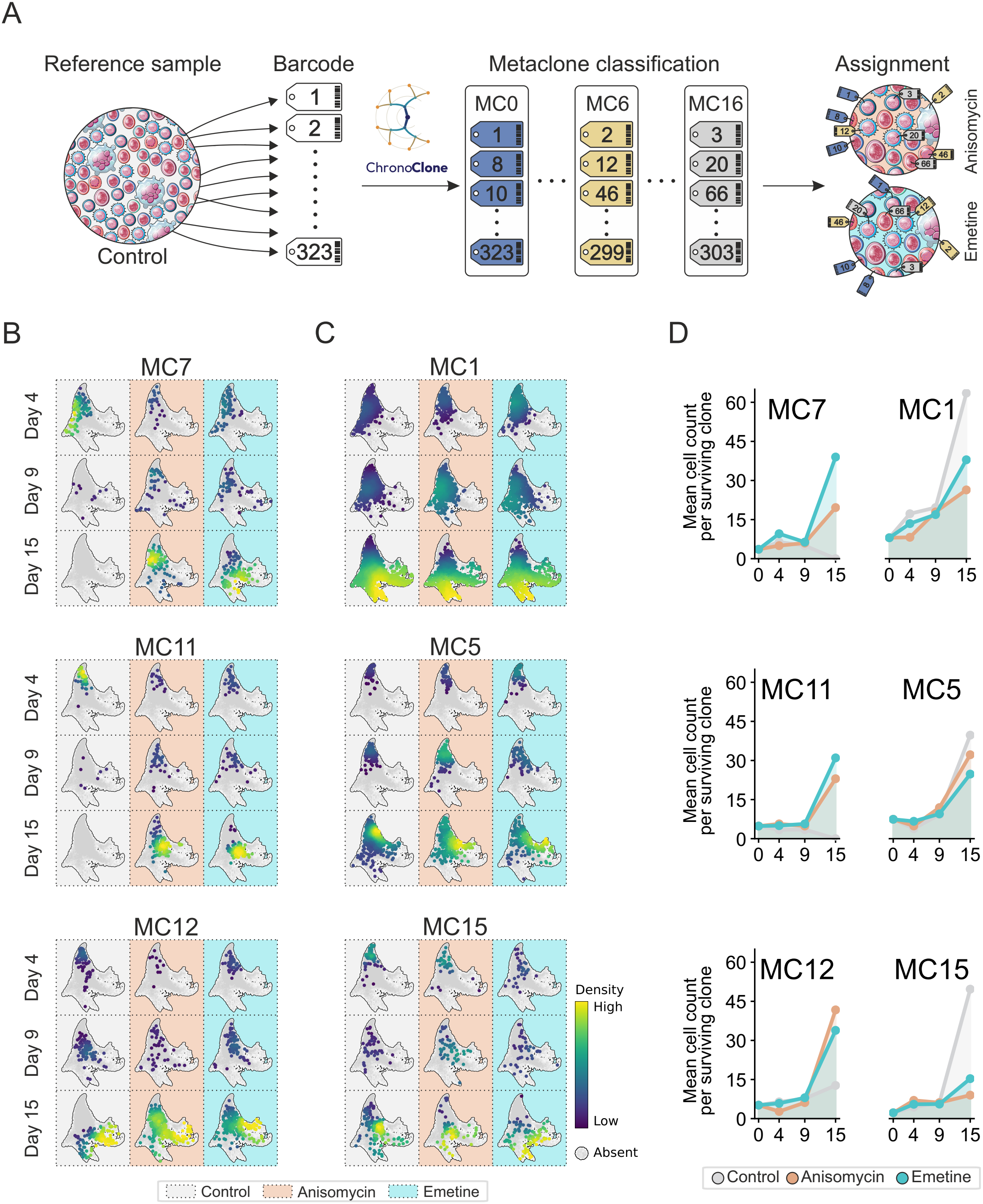
| Quantitative Clonal Tracking Defines Affected and Tolerant Fates Under Translational Stress. A. Schematic of the experimental design. Barcoded cells were split allowing for direct comparison of identical clones (shared barcodes). Control cells were classified into metaclones through ChronoClone^27^, and the metaclone label was transferred to treatments via the clonal barcode shared with control condition. B-C. Density UMAPs of treated clones. Metaclones MC1, MC5, MC7, MC11, MC12 and MC15 are shown; columns represent treatment conditions (Control - grey; Anisomycin - orange; Emetine - teal). Rows display timepoint-resolved distributions across days 4, 9, and 15. B. Translation stress affected metaclones exhibiting accelerated differentiation kinetics. C. Translational stress affected metaclones exhibiting delayed differentiation kinetics. D. Mean cell counts per surviving clone per metaclone across days 0, 4, 9, and 15, stratified by treatment condition (Control - grey, Anisomycin - orange, Emetine - teal). Individual metaclones show divergent responses to translation stress: MC7, MC11 and MC12 show expansion of cell numbers under stress conditions across time; whilst MC1, MC5 and MC15 show less cell production under stress conditions. Connecting lines illustrate temporal dynamics for each treatment arm.

Among the metaclones dominated by TSA clones, the perturbations systematically decoupled normal kinetics into two non-overlapping phenotypic trajectories: a delayed differentiation profile and an accelerated differentiation profile. Specifically, a subset of affected metaclones (including MC6, MC7, MC8, MC9, MC10, MC11, MC12, and MC16) demonstrated a persistent accumulation of immature cells at late timepoints and reduced occupancy of mature compartments, consistent with slowed differentiation (Figures 3B and S2A). Conversely, other affected metaclones (including MC1, MC5, and MC15) exhibited accelerated differentiation kinetics, displaying a premature shift toward mature progenitor states at earlier timepoints (Figure 3C). Quantitative cell-abundance analysis across the longitudinal timecourse further substantiated these divergent TSA phenotypes, revealing distinct proliferative alterations under stress (Figures 3D and S2B). Delayed trajectories were frequently coupled with compensatory hyper-proliferation or numerical cell accumulation per surviving clone across days 9–15 (e.g., MC2, MC7, MC11, MC12, MC14), while accelerated trajectories typically displayed reduced cellular outputs (e.g., MC1, MC8, MC15), consistent with rapid exhaustion of the pool. Strikingly, neither baseline homeostatic kinetics nor day 0 transcriptional profiles among the metaclones could accurately predict whether a clone would adopt a TSA or TST fate. Together, these data demonstrate that translation elongation stress uncovers a hidden layer of functional heterogeneity among seemingly identical stem cells, driving divergent clonal trajectories that only become visible through clonally and time-resolved analyses.

### A Previously Unrecognised Axis of Translation Resilience in Primitive HSPCs

Even highly tolerant metaclones still contained individual stress-sensitive clones, demonstrating that whether a clone is affected or tolerant cannot be predicted solely from its baseline kinetic classification. We therefore reasoned that the TSA-versus-TST dichotomy represents a fundamental, cell-intrinsic property per se, possibly reflecting a previously unrecognised axis of cellular resilience or stability. We therefore partitioned all founding day 0 HSPCs purely by this binary trait to evaluate translational vulnerability as a generic property spanning the entire haematopoietic hierarchy (Figure 4A). Crucially, this TSA verses TST categorization of individual clones agreed between the two inhibitors more often than expected by chance (62.8% against 51.4%; kappa = 0.23, p = 0.001), consistent with inherent susceptibility/resilience to the translation elongation inhibition irrespective of the specific pharmacological agent used (Figure S3A).

**Figure 4.**
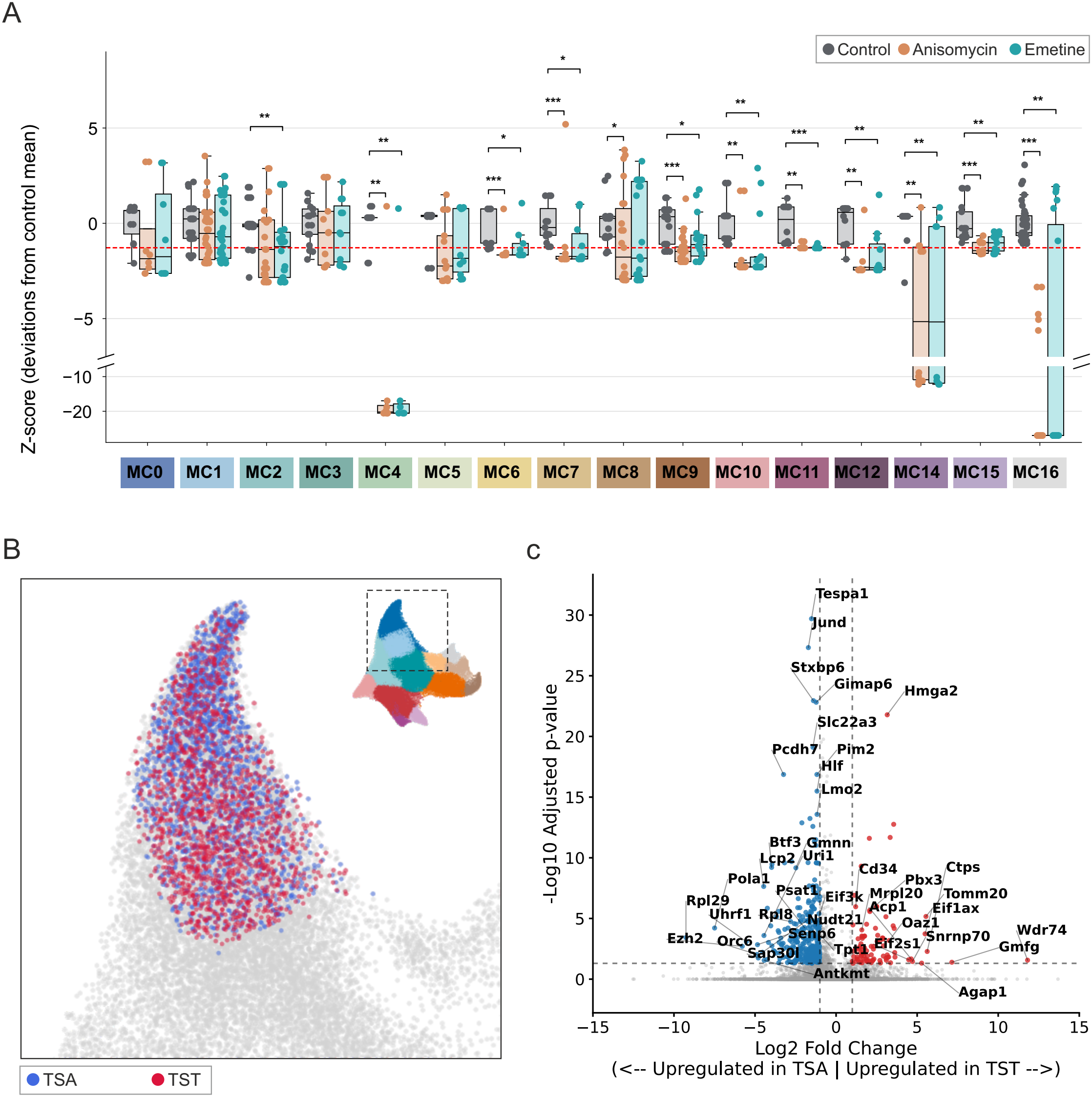
| A Previously Unrecognised Axis of Translational Resilience in Primitive HSPCs. A. Box plots of clone-level similarity scores, represented as standardised trajectory similarity relative to the matched control distribution, across metaclones and conditions. The dashed red line indicates the lower bound of the 90% confidence interval of the control distribution. Statistical significance was assessed using the Mann–Whitney U test. * p-value <0.05, ** p-value <0.01 and *** p-value <0.001. B. UMAP projection of HSPCs across all time points, coloured by clonal response class; affected: TSA – blue; and tolerant: TST - red. C. Volcano plot comparing gene expression in HSPCs between TSA and TST clones. Blue indicates genes significantly upregulated in TSA (affected) cells, and red indicates genes significantly upregulated in TST (tolerant) cells. Significance thresholds were set at |log_2_FC|>1.0 and adjusted P<0.05.

Projecting these binary definitions back onto the baseline day 0 HSPC transcriptomic landscape revealed a continuous gradient rather than rigid boundaries. TSA cells, e.g. those pre-destined for translational response, exhibited some enrichment at the distal tip of the HSPC cluster, co-localising with the most primitive stemness expression programs (Figure 4B). However, this segregation was by no means absolute, since a substantial fraction of TSA cells resided away from this primitive tip, and conversely, numerous TST cells were interspersed deep within the most immature compartment. This overlap demonstrates some association of translational resilience in PVA cultures with the HSPC developmental hierarchy, yet the position of a given cell on a traditional differentiation manifold is insufficient to capture the discrete functional property of TSA vs TST.

To explore the molecular circuitry associated with this newly defined axis of resilience, we performed differential gene expression analysis directly between day 0 TSA and TST cells (Figure 4C). This approach uncovered a transcriptional program that included a small number of genes previously identified in other scRNA-seq signatures of HSC subpopulations, such as classic dormancy^3^, activation^29^, or canonical stemness cascades^7,30^. Importantly however, the TSA vs TST comparison did not directly map onto any of these previously defined signatures and predominantly consisted of genes not previously associated with canonical stemness or subpopulation identity. Specifically, TSA cells were characterised by the upregulation of factors promoting HSC function, most notably Hlf and Lmo2, alongside genes not necessarily considered to indicate HSC stemness including Tespa1, Jund, and Pcdh7. Resilient TST cells on the other hand up-regulated genes associated with a transition away from deep quiescence into active progenitor states, including Cd34 and Cdk4. Together, these findings reveal that the underlying molecular programs associated with the TSA vs TST phenotype represent a transcriptomic axis that operates independently of classical stemness or dormancy paradigms.

### In Vivo Portability and Evolutionary Conservation of the Translation Resilience Program

Following our identification of robust transcriptional divergence between TSA and TST HSPCs within PVA cultures, we next sought to build a predictive mathematical classifier based on these 374 differentially expressed genes, enabling us to explore the broader physiological relevance of this newly uncovered program. Using a bootstrap differential expression framework, we performed 100 iterations of random cell subsampling between the TSA and TST cohorts. Genes were strictly filtered to retain only those reaching statistical significance (|log_2_FC|>0.5, adjusted P < 0.01) in at least 70% of the bootstrap iterations, yielding a highly stable core set of candidate biomarker genes. To ensure cross-dataset portability and safeguard against technical batch effects or variations in sequencing depth, we enforced a within-cell rank-based normalisation to the candidate feature matrix and trained an ElasticNet-penalised logistic regression model to isolate the most parsimonious predictive signature (Figure 5A). Negative coefficients, associated with the vulnerable TSA phenotype, included genes implicated in acute stress responses and transcriptional pausing (e.g., Jund, Stxbp6), whereas TST-associated positive coefficients included factors driving chromatin remodelling and progenitor activation (e.g., Hmga2, Pbx3, Slc22a3).

**Figure 5.**
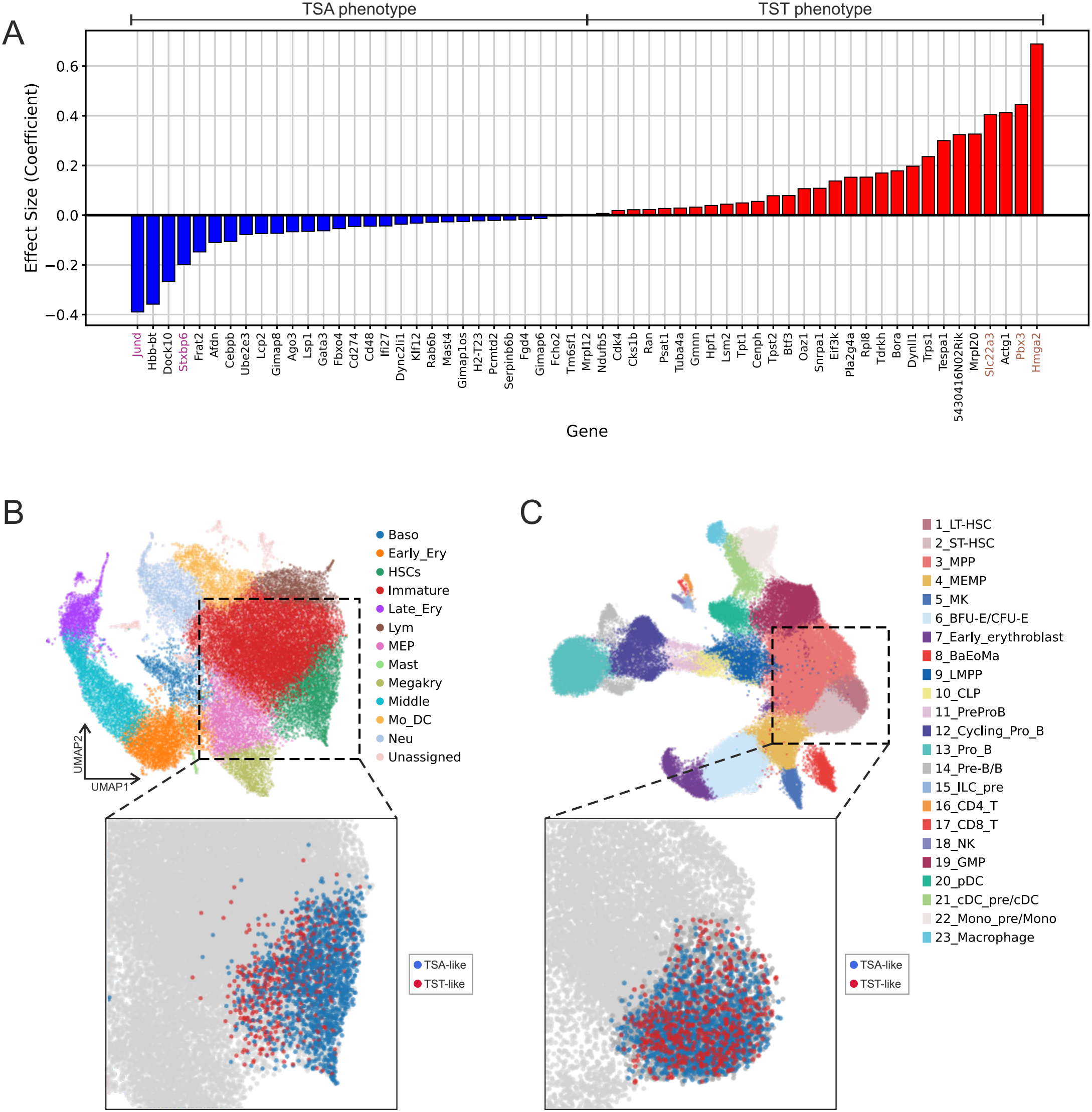
| In Vivo Portability and Evolutionary Conservation of the Translational Resilience Program. A. Gene coefficients derived from the ElasticNet-penalised logistic regression model trained on rank-normalised expression data. Negative coefficients (blue) define genes driving response to treatment and cellular plasticity; positive coefficients (red) delineate drivers of stress tolerance and cellular commitment. B. UMAP projections of an independent primary murine haematopoiesis scRNA-seq dataset^31^ annotated as in original publication by transcriptomically defined cell type and showing model-predicted committed labels. The plastic program strongly localises to the most primitive HSC compartment: affected TSA - blue, and tolerant TST - red. C. UMAP projections of primary human CD34+ bone marrow HSPCs of 29, 30, 32 years of age^32^, annotated by cell type and mapped plasticity and committed labels, demonstrating evolutionary conservation of the committed (tolerant TST) program the multipotent progenitor fraction: affected TSA - blue, and tolerant TST - red.

By establishing data-driven percentile cutoffs based on a target label purity of 70%, we next applied this model to classify individual cells from external datasets into TSA-like, TST-like, or unclassified states (Figure S4A). To evaluate whether this pipeline, derived entirely from in vitro cultured HSPCs, mirrors in vivo physiology, we deployed the rank-based scoring algorithm across multiple independent in vivo datasets. When applied to a published primary murine scRNA-seq haematopoiesis dataset^31^, the unperturbed in vivo landscape recapitulated our in vitro discoveries; TSA-like cells were enriched within the most primitive, transcriptionally naive HSC/HSPC compartment, whereas TST-like cells aligned with populations transitioning toward downstream multipotent progenitors (Figure 5B). To determine if this murine-derived signature is conserved in human biology, we mapped the mouse genes to their human orthologs and scored primary human young adult CD34^+^ HSPCs^32^. Consistent with our observations in primary mouse bone marrow, the most immature populations were enriched for the TSA-like state, whereas human CD34^+^ cells transitioning toward multipotent progenitors were enriched for the TST-like state (Figure 5C). This consistent partitioning across species demonstrates evolutionary conservation of our newly identified translation resilience program and points to potentially broad implications for human health and disease.

### Translation Resilience Aligns with Stem Cell Ontogeny and Predicts Clonal Dominance

To explore how TST clones might withstand translation stress, we systematically interrogated the TST gene signature to reveal distinct groupings (Table S3). A first group of genes was related to self-renewal and proliferative programmes, featuring Hmga2, a classic driver of oncofoetal self-renewal^33,34,35^, Pbx3, a homeobox cofactor vital for early progenitor expansion, and Tpt1, a pioneer factor in somatic reprogramming. A second group likely buffers against protein-synthesis stress, containing structural ribosomal components (Mrpl20, Rpl8), initiation factors (Eif3k, Btf3), and Oaz1, a negative feedback regulator of cellular polyamine synthesis. This is coupled with metabolic and mitotic safeguards, notably Psat1, the engine of the L-serine biosynthesis pathway that fuels antioxidant production to neutralize proteotoxic stress. This analysis therefore suggests that TST clones effectively maintain a translationally buffered state of structural resilience by deploying several distinct programs.

Given the association of the TST signature with foetal gene programs, we next explored possible connections with developmental time and pre-malignant evolution. Across human CD34⁺ HSPCs spanning foetal liver to aged bone marrow, the proportion of TSA-classified cells increased progressively with age (Figure S4B). Moreover, primary cells from a Calr del52 (type 1) pre-leukaemic mouse model revealed a significant shift towards elevated TST probabilities compared to non-mutated control HSCs^36^ (Figure 6A-B). The same was observed in human primary stem cells from type 1 CALR-mutant myeloproliferative neoplasms (MPNs)^37^, where mutant cells carried significantly higher TST scores than intra-individual non-mutated HSCs; a within-patient comparison that controls for donor, age, treatment and sample processing (Figure 6C). Of note, neither mouse models nor patient cells with the other canonical MPN mutation JAK2V617F showed the same pattern (data not shown). Finally, we analysed HSPCs from Diamond-Blackfan Anaemia (DBA) patients^38^, where translational capacity is limited by depletion of the functional ribosome pool through ribosomal protein gene mutations^19^. We observed significantly lower TST scores in patients than in controls (Figure 6E). Together these findings position CALR-mutant MPN and DBA at opposite ends of a translational stress axis operating in primary human HSPCs, and correlating with enhanced vs decreased stem cell fitness respectively.

**Figure 6.**
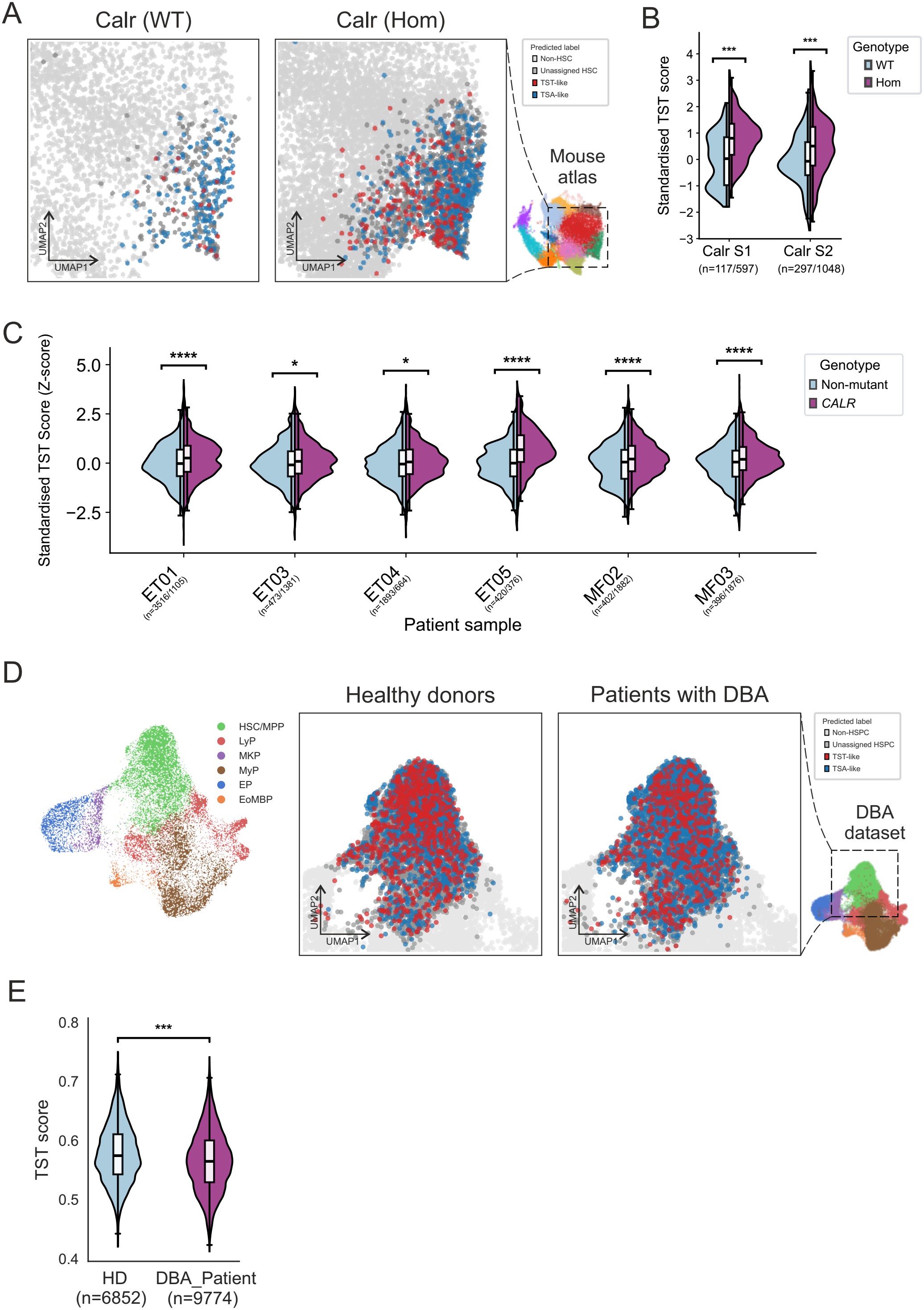
| Translational Resilience Aligns with Stem Cell Ontogeny and Predicts Clonal Dominance. A. UMAP projections of a scRNA-seq Calr-52bp deletion murine model annotated as in the original publication by cell type transferred from a reference haematopoietic landscape, and showing model-predicted labels in HSCs^4136^. A decisive shift can be detected in pre-leukaemic Calr mutant cells, with tolerant (TST) cells being more prevalent in the most primitive HSC compartment: affected, TSA - blue, and tolerant, TST - red. B. Violin plots showing increased probability of TST (tolerant) in Calr mutant cells compared to experimentally matched WT cells. WT cells - light blue, Calr hom cells - magenta. Statistical significance was assessed using the Mann–Whitney U test (two sided). * p-value <0.05 and ** p-value <0.01, *** p < 0.001. C. Patient data from a GoT dataset^37^, allowing the simultaneous detection of somatic mutations and scRNA-seq from single cells within an individual patient (with n = x|y; x is the number of non-mutant cells and y is the number for CALR mutant type 1 cells). Violin plots showing standardised TST probability score. Non-mutant cells - light blue, CALR mutant cells (type 1) - magenta. Two-sided Mann-Whitney U test within each patient, without multiple comparison correction; * p ≤ 0.05, ** p ≤ 0.01, *** p ≤ 0.001, **** p ≤ 0.0001. D. UMAP showing transcriptomically defined cell type annotation as in the original publication^38^ Location of cells with TST (red) and TSA (blue) classification on healthy donors and patients with DBA, TST is displayed on top of the rest of the cells, HSPC (HSC/MPP) unassigned cells are coloured dark grey while non HSPC cells are light grey. E. TST score from the HSC/MPP population of healthy donors (HD) and patients with Diamond Blackfan Anaemia (DBA)^38^ from 3 healthy donors (6852 cells) and 6 patients (9774 cells). Two-sided Mann-Whitney U test with individual cells as the unit of analysis; * p < 0.05, ** p < 0.01, *** p < 0.001.

## Discussion

How individual stem cell clones respond to chronic wear and tear stress represents a core challenge in stem cell biology. While static single-cell transcriptomics has mapped extensive cell-state heterogeneity within the unperturbed haematopoietic compartment, snapshot measurements are not designed to predict long-term function including chronic stress resilience. By pairing a high-fidelity, matched-pair PVA split-culture system with longitudinal LARRY barcoding, this study successfully bridges the gap between baseline cellular states and dynamic clonal fates under chronic perturbation. Our finding that translation elongation stress spares bulk population composition while causing highly divergent, clone-specific perturbations reveals a fundamental feature of stem cell regulation: critical determinants of clonal fitness can be masked at the population level and can only be decoded through temporally resolved, clonally matched tracking.

At steady state, homeostatic mouse HSC behaviour in expansion cultures organizes into 16 reproducible archetypes, or metaclones, that are only partially predicted by baseline transcriptional profiles. Moreover, exposure to chronic ribosome collision stress revealed that susceptibility to translation stress is not confined to specific metaclones. Instead, TST and TSA clones were present across all metaclones, and were consistent across two distinct pharmacological stressors (anisomycin and emetine). These findings establish the TSA/TST dichotomy as a pervasive cellular resilience axis that operates across, and is largely independently of, canonical HSC states.

When projected back onto the native, unperturbed haematopoietic landscape, the most transcriptionally primitive, naive long-term HSCs are, on average, the most vulnerable to translational stress. This inverse relationship between classical stemness and translational resilience challenges conventional models of stem cell robustness. Highly primitive, quiescent HSCs are known to maintain low rates of protein synthesis^20^, where even a low-to-intermediate burden of ribosome collisions may saturate basal mRNA quality control or ribosome rescue pathways, thereby derailing homeostatic behaviours. Conversely, actively cycling HSPCs (enriched for the TST state) possess highly upregulated translational machinery, including cell-cycle and ribosome biogenesis networks, which may provide a superior biochemical buffer against elongation blocks, allowing TST clones to absorb a sublethal collision burden without destabilising their long-term trajectories.

When the translational resilience threshold is breached, vulnerable TSA clones decouple into divergent phenotypic behaviours rather than mounting a uniform response. Accelerated TSA clones undergo premature commitment and rapid primitive pool depletion, resembling classic stress-induced exhaustion. Conversely, delayed TSA clones exhibit a differentiation block coupled with compensatory hyper-proliferation, which may reflect a state of heightened fitness. This phenotypic bifurcation demonstrates that chronic translational stress actively rewires clonal trajectories, exposing latent behavioural programs invisible under steady-state conditions.

Using a machine-learning classifier trained on the core TSA/TST signature, we confirmed that this resilience axis is preserved across unperturbed in vivo murine haematopoiesis and primary human CD34^+^ progenitor populations. Conserved across both species, primitive, naive stem cell compartments are enriched for the sensitive TSA state, whereas the TST state is more broadly distributed including downstream HSPCs. TST resilience is characterised by embryonic self-renewal (Hmga2, Gmnn, Pbx3, Tpt1), protein-synthesis machinery (Mrpl20, Oaz1) and metabolic buffering programs (Psat1). Across ontogeny, foetal liver HSCs are heavily biased toward the resilient TST state, whereas chronological ageing is accompanied by a progressive shift toward the translationally sensitive TSA state, offering a molecular rationale for the declining stress tolerance of the ageing haematopoietic system^39^.

This ontogenic perspective provides a fresh lens through which to understand both pre-malignant clonal expansion and frank leukaemic transformation. It was reported recently that homeostatic HSCs suppress translation rates to maintain self-renewal and avoid proteotoxic exhaustion^20^, yet pre-malignant expansion is likely associated with translational and proteostatic strain. Applying our classifier across human and murine models of myeloproliferative neoplasms (type 1 CALR mutants) and bone marrow failure (Diamond-Blackfan anaemia) revealed opposing shifts. Pre-malignant and leukaemogenic states displayed elevated TST signatures, whereas conditions with genetically restricted ribosomal capacity showed reduced TST scores. Rather than somatic drivers inducing this program de novo, our findings support an evolutionary selection model: oncogenic mutations confer a decisive fitness advantage when arising in a founding stem cell that already possesses a pre-existing TST state. This foetal-like metabolic and translational buffer insulates mutant clones against chronic inflammatory and proteotoxic stress, enabling them to outcompete healthy, stress-sensitive neighbours, sustain self-renewal, and achieve long-term clonal dominance. This aligns with recent evidence demonstrating that Dnmt3a-mutant HSCs co-opt adaptive proteostasis networks (such as Hsf1 activation) to withstand age and inflammation associated proteotoxic stress^39^. Moreover, type 1 CALR mutations interfere with proteostasis but consequently show an elevation of the unfolded protein response pathway providing a likely buffer^40^. DBA on the other hand is characterised by insufficient ribosome capacity, which we show is accompanied by an increase of TSA classified cells. Uncoupling translational tolerance mechanisms from stem cell self-renewal could offer an attractive therapeutic window to selectively impair mutant clonal dominance while sparing normal haematopoietic stem cell function.

Although defined here in blood, the pathways governing this resilience axis reflect universal mechanisms of protein homeostasis, metabolic buffering, and stress management. As such, the TSA/TST paradigm likely extends well beyond haematopoiesis, offering fundamental insights into conditions where chronic stress exhausts stem cell capacity, from regenerative failure in chronically inflamed or fibrotic organs to somatic clonal selection and tumour initiation. Decoding how translational wear and tear dictates somatic fitness may therefore offer a unifying framework for promoting healthy ageing across human biology.

## Supplemental Figures

**Supplemental Figures Figure S1 | Spectral Flow Cytometric Characterisation of PVA-Expanded HSPCs Under Chronic Translational Stress and Additional Transcriptomics Data, Related to Figure 1**

**A.** Spectral flow cytometry of ribosome inhibitor treatments at different concentrations: anisomycin at 10 ng/mL, 100ng/mL, 1µg/mL, 10µg/mL and 100µg/mL; emetine at 50 ng/mL, 250ng/mL, 2.5µg/mL, 25µg/mL and 50µg/mL. Final concentrations were selected from surviving culture conditions: anisomycin at 10ng/mL, and emetine at 50ng/mL. Each treatment was performed for 15 minutes every 2-3 days, after which the media was changed. At day 15, cells were collected and analysed by spectral flow cytometry. LSK – lineage^-^, sca-1^+^, c-kit^+^; ELSK – EPCR^+^, lineage^-^, sca-1^+^, c-kit^+^ (pHSC – phenotypic HSC), SEELSK – CD150^+^ (SLAM), esam^+^, EPCR^+^, lineage^-^, sca-1^+^, c-kit^+^. B. Spectral flow cytometry landscape of combined control, anisomycin and emetine samples at day 15. HSC - haematopoietic stem cells, HSPC - haematopoietic stem/progenitor cells, MEP - Megakaryocytic-erythroid progenitors, CMP -Common Myeloid Progenitor, GMP - Granulocyte-Monocyte Progenitor, Mk prog - Megakaryocyte progenitor, MEMP - Megakaryocyte-Erythroid-Mast cell Progenitor, GMDP - Granulocyte, Monocyte and Dendritic Cell Progenitor, Mono pro - monocyte progenitor, Baso/Mast pro – Basophil Mast cell progenitor. C-D. UMAP of ESLAM HSC progeny at day 15 of the same experiment performed for scRNA-seq (biological sample number 3). Experiment shows cells with the most extreme MELD^42^ differential abundance scores between anisomycin (C) or emetine (D) and control. Differential abundance analysis performed using MELD. Sample-associated densities were estimated separately for each technical replicate on the 21-component PCA embedding (MELD; β=5-, k=15 nearest neighbours) and a per-cell score was calculated as the difference between treatment and Control densities of matched replicates, averaged across the 4 replicate pairs. Cells at or above the 90^th^ percentile of the score distribution are labelled treatment-enriched (anisomycin, orange; emetine, teal), cells at or below the 10^th^ percentile are labelled Control-enriched (grey), and the remaining 80% of cells are labelled not enriched (beige). Percentile cut-offs define the most differentially abundant regions as a qualitative test. E. Fraction of cells assigned to each cell type per technical replicate in control, anisomycin and emetine conditions. Boxes show the median and interquartile range (25th to 75th percentile), whiskers extend to the most extreme values within 1.5 × the interquartile range, and dots show individual replicates (n = 4 technical replicates per condition, pooled from 3 to 5 mice). Fractions were logit-transformed, and each treatment was compared with Control using a two-sided Welch’s t-test, with Benjamini-Hochberg correction across populations within each treatment comparison. * FDR < 0.1; comparisons not marked had FDR ≥ 0.1. F. Number of differentially expressed genes per cluster, per time point following treatment with either anisomycin or emetine. Statistical significance was assessed using the Mann–Whitney U test. * p-value <0.05, ** p-value <0.01 and *** p-value <0.001. G. Mitochondrial gene counts for control (C), anisomycin (A), and emetine (E), showed significant but small changes. Statistical significance was assessed using the Mann–Whitney U test. * p-value <0.05, ** p-value <0.01, *** p-value <0.001, and **** p-value <0.0001.

**Figure S2| Full Metaclone Analysis for the Identification of Different Clonal Behaviours.**

A. Density UMAPs of treated clones. All metaclones (MC) are shown (n= number of clones present within each metaclone; we show metaclone with n > 10); columns represent individual metaclone and rows display timepoint-resolved distributions across days 4, 9, and 15. Treatment conditions (control - grey; anisomycin - orange; emetine - teal). Yellow indicates high cell density; purple indicates low density. Grey areas represent uninhabited regions of transcriptional space relative to control populations. B. Mean cell counts per surviving clone per metaclone across days 0, 4, 9, and 15, stratified by treatment condition (control - grey; anisomycin - orange; emetine - teal). All metaclones are shown. Connecting lines illustrate temporal dynamics for each treatment arm.

**Figure S3 | Distribution of Tolerant and Affected Clones Across Treatments and Clones**

A. Agreement of TST and TSA calls between anisomycin and emetine. Each dot is one LARRY clone, placed by its similarity z-score under anisomycin (x axis) and under emetine (y axis). The similarity z-score measures how closely the cell type output of a treated clone over time matches that of the control clones of its metaclone, relative to the variation among those control clones (see ChronoClone^27^. Axes are on a signed log scale, sign(z) x ln(1 + |z|), with z-scores below -100 set to -100. Dashed lines mark z = -1.282, the 10th percentile of a standard normal distribution: for each inhibitor, clones above the line are classed as translational stress tolerant (TST) and clones on or below it as translational stress affected (TSA). Main panel: clones with a z-score under both inhibitors (n = 199); boxes give the number and percentage of these clones in each quadrant. Of these, 44 (22.1%) were TST under both inhibitors, 81 (40.7%) TSA under both, 45 (22.6%) TSA under anisomycin and TST under emetine, and 29 (14.6%) TST under anisomycin and TSA under emetine. Calls agreed for 125 clones (62.8%), against 51.4% expected by chance (Cohen’s kappa = 0.23, 95% CI 0.10 to 0.37; two-sided Fisher’s exact test, odds ratio = 2.7, p = 0.001). Side strips: clones with a z-score under one inhibitor only, placed at that z-score (bottom, anisomycin only, n = 43; left, emetine only, n = 31) and not included in the quadrant counts. Filled dots, clones not recovered under the other inhibitor (no cells, although at least 3 were expected from the size of the clone in the control; Poisson P < 0.05); open dots, clones too small for their absence to be informative. Dot area is proportional to the number of cells in the clone across all conditions and days.

**Figure S4 | Translational Stress Tolerance-Like and Translational Stress Affected-Like Responses Using a Score Percentile**

A. Percentile cut-offs for calling TSA-like and TST-like cells. Control-arm HSC/HSPC cells were scored with the classifier and split into 5% TST-score percentile bins. Lines show the proportion of cells from TSA (red) and TST (blue) clones in each bin. Cut-offs were set at the outermost bins reaching 70% purity (grey line): bottom 30% TSA-like (red dashed line) and top 10% TST-like (blue dashed line), with the rest unassigned. The same percentiles were applied within the HSC/HSPC compartment of each external dataset. B. Box plots showing the model-predicted committed labels across the human lifespan, probability score is shown per donor in the primary human CD34+ dataset^32^. Proportion of responder cells (TSA) can be seen to increase with age. Statistical significance was assessed using the Mann–Whitney U test (two sided). * p-value <0.05 and ** p-value <0.01.

**Figure S5 | Gating Strategies Used for Sorting and Analysis of Cultured Cells**

A. Gating strategy for ESLAM cells. First, debris was removed and cells were selected from a Forward Scatter (FSC) versus Side Scatter (SSC) plot. Second, doublets or clustered cells were removed by using FSC and Trigger Pulse Width. Third, live cells were selected as negative of 7-Aminoactinomycin D. Fourth, CD48^-^ cells were selected along with CD150^+^ for the SLAM gate. And fifth, and final step, cells were selected as CD45^+^ and EPCR^+^ cells as shown in figure. B. Selection of LARRY barcoded cells using EGFP expression. First, debris was removed and cells were selected from a Forward Scatter Area (FSC-A) versus Side Scatter Area (SSC-A) plot. Second, doublets or clustered cells were removed by using FSC-A versus Forward Scatter Height (FSC-H). Third, live cells were selected as negative of 7-Aminoactinomycin D. Fourth, cells were selected using blue laser (488) and a bandpass detector at 530/30 for positive signal for LARRY barcoded EGFP positive cells. C. Gating strategy for cells for analysis in spectral flow cytometry. Cells were distinguished from debris using FSC-A and SSC-A, step 1. Single cells were selected from step 1 using FSC-H versus FSC-A to exclude doublets, step 2. Live cells were selected from step 2 as 7-AAD-negative events.

## STAR Methods

### Method details

#### Mice

All animal experiments were conducted in accordance with the UK Animals (Scientific Procedures) Act 1986 under Home Office project licence (PPL PP3188924) and were approved by the University of Cambridge University Biomedical Services Animal Welfare and Ethical Review Body. C57BL/6J mice were bred in house and used at 8 to 12 weeks of age. A total of 6 male and 8 female mice were used. Each biological replicate comprised of bone marrow pooled from 2 male and 2 to 3 female mice (replicate 1: 2 male and 3 female; replicate 2: 2 male and 3 female; replicate 3: 2 male and 2 female). Sex was not analysed as an experimental variable.

#### Isolation of ESLAM HSCs

Bone marrow was harvested from the spine, sternum, femurs, tibia, and pelvic bones by crushing in DPBS containing 2 mM EDTA and passed through 70 µm cell strainer. All subsequent steps were performed on ice. Red blood cells were lysed with ammonium chloride solution (STEMCELL Technologies) for 10 min, and lineage-negative (Lin−) cells were enriched using the EasySep™ Mouse Hematopoietic Progenitor Cell Isolation Kit (STEMCELL Technologies) according to the manufacturer’s instructions with only 1 magnetic incubation step. Cells were stained with anti-mouse CD45-FITC (clone 30-F11; BioLegend), CD150-PE/Cyanine7 (clone TC15-12F12.2; BioLegend), CD48-APC (clone HM48-1; eBioscience, Thermo Fisher Scientific) and EPCR-PE (clone RMEPCR1560; STEMCELL Technologies) at 2 µl per mouse in DPBS for 30 min on ice. 7-Aminoactinomycin D (7-AAD; Invitrogen, Thermo Fisher Scientific; 1:1000) was added immediately before sorting to exclude dead cells. ESLAM HSCs, defined as CD45+EPCR+CD48−CD150+^43^, were sorted on a BD Influx cell sorter (BD Biosciences) using a 100 µm nozzle in purity mode, after gating on singlets and 7-AAD cells (Figure S5A). Sorted cells were collected into 500 µL DPBS in sterile microcentrifuge tubes and seeded within 30 min into Corning BioCoat 96-well flat-bottom human fibronectin-coated plates (Corning) for LARRY barcode transduction followed by ex vivo expansion culture, as described below. The three biological replicates were sorted on the same day.

#### LARRY barcode transduction

LARRY lentiviral particles were produced by co-transfecting HEK293T cells (RRID:CVCL_0063) with the LARRY barcode library and packaging plasmids psPAX2 (Addgene Cat# 12260) and pMD2.G (Addgene Cat# 12259), using the TransIT Lentivirus System (Mirus Bio). Cells were cultured in DMEM supplemented with 10% foetal bovine serum (FBS), 1% L-glutamine and 1% PenStrep. The culture medium was replaced 24 h post-transfection, and viral supernatants were harvested at 48 h. Lentiviral particles and concentrated by ultracentrifugation (20,000 x g for 2h at 4°C), resuspended in StemSpan™ SFEM (STEMCELL Technologies), aliquoted and stored at -80°C until use. Viral titres were determined by in transduced HEK293T cells to calculate the multiplicity of infection (MOI).

Immediately after sorting, ESLAM HSCs were seeded at 1,000 cells per well into Corning BioCoat 96-well flat-bottom human fibronectin-coated plates (Corning, Cat# 10738692) containing 200 µL of expansion medium (composition detailed below). Cells were pre-stimulated for 2 h to allow them to settle at the bottom of the wells before transduction with the LARRY lentiviral barcode library^13^ (kindly provided by Alejo Rodriguez-Fraticelli, Addgene Cat# 140024) at a multiplicity of infection of 75. No transduction enhancer was used. After 12 h, a complete medium change was performed to remove the viral inoculum.

Transduction efficiency, measured as the proportion of eGFP-positive cells by flow cytometry on day 14, was 14.86% (mean of three biological replicates; Figure S5B). At this efficiency, approximately 1.14% of labelled cells are expected to carry more than one integration under a Poisson model; multiple-barcoded cells were excluded from clonal analysis as described below. Given a library complexity of 500,000 unique barcodes and labelled cells per replicate, the probability that two independently labelled clones share a barcode is 0.55.

#### PVA based expansion media cultures

Sorted ESLAM HSCs were cultured in serum-free, albumin-free medium as described previously^11,44^, with the modifications stated below. The medium consisted of Ham’s F-12 Nutrient Mix with L-glutamine (Gibco, Cat# 21765037) supplemented with 1x Insulin-Transferrin-Selenium-Ethanolamine (ITS-X; Gibco, Cat# 51500056), 10 mM HEPES (Gibco, Cat# 15630049), 1x Penicillin-Streptomycin-Glutamine (Gibco, Cat# 10378016), 1 mg/mL (0.1% w/v) polyvinyl alcohol (PVA; Sigma-Aldrich, Cat# P8136), 100 ng/mL animal-free recombinant murine thrombopoietin (PeproTech, Cat# AF-315-14) and 10 ng/mL animal-free recombinant murine stem cell factor (PeproTech, Cat# AF-250-03).

PVA was prepared as a 100 mg/mL (10% w/v) stock in Water for Injection (Gibco, Cat# A1287301) in a heatproof glass bottle, dissolved by autoclaving, aliquoted and stored at 4 °C for up to 3 months. Thrombopoietin and stem cell factor were reconstituted in Ham’s F-12 without PVA at 100 µg/mL each, aliquoted and stored at -80 °C; working aliquots were held at 4 °C and used within one week of thawing. Thrombopoietin stock was diluted 1:1,000 and stem cell factor stock 1:10,000 into the final medium. Medium was prepared fresh and only pre-warmed to 37 °C before each change of media.

ESLAM HSCs were sorted into a microcentrifuge tube containing PVA based media. A total of 5000 ESLAM cells were transferred into 5 wells, at a concentration of 1000 cells per well, of Corning BioCoat human fibronectin-coated 96-well flat-bottom plates (Corning, Cat# 354409) containing 200 µL of medium and maintained at 37 °C in 5% CO2 and 20% O2.

This was performed 3 times using different biological samples. Complete medium changes were performed every 2 to 3 days from day 3 onwards. The 5 wells per biological replicate were pooled and split on day 14 at a ratio of 1 into 4, for a total of 20 wells and constitute technical replicates within each biological replicate. Treatments were performed from day 14 until day 29 of culture as described below. Perimeter and unused wells were filled with sterile water.

#### Translational elongation inhibitor treatment

To induce transient ribosome stalling, cultures were pulsed with either anisomycin (10 ng/mL, approximately 37.7 nM; Sigma-Aldrich, Cat# A9789) or emetine hydrochloride hydrate (50 ng/mL, approximately 90 nM; Cayman Chemicals, Cat# 21048, supplied by Cambridge Bioscience) every 2 to 3 days, giving 6 pulses in total over the 14-day culture (days 2, 4, 7, 9, 11, 13). Anisomycin and emetine were selected because they inhibit translation elongation through distinct sites, the 60S peptidyl transferase centre and the 40S E-site respectively, so that shared effects are unlikely to reflect off-target activity of a single compound^45,46^.

Stock solutions were prepared in DMSO at 20 mg/mL (anisomycin) and water at 5 mg/mL (Emetine) and stored at -20°C. Immediately before each pulse, stocks were diluted in pre-warmed culture medium to a 5x working concentration. Each pulse was delivered by adding 50 µL of the 5x concentrate to the existing 200 µL of culture medium, giving a final volume of 250 µL at 1x, and plates were returned to 37 °C for 15 min. The inhibitor-containing medium was then fully removed by pipette and replaced with 200 µL of fresh inhibitor-free medium, which also served as the scheduled complete medium change. Vehicle control cultures received DMSO at the same final concentration 0.00005% v/v and were handled identically at every pulse, including the medium change. All wells within a biological replicate were treated identically.

#### Spectral flow cytometry of PVA based media cultures

Analysis of spectral flow data followed similar steps to our previous work with some variations^47^. At day 29 (day 15 of treatment), cultured cells were collected into V-bottom plates (Greiner Bio-One, Cat# 651261) and centrifuged at 300 rcf for 6 min at 4°C. Cells were stained in 50 µL of a 25-colour fluorochrome-conjugated antibody cocktail (Table S4) for 30 min at 4°C, washed once in DPBS, and resuspended in DPBS containing 7-aminoactinomycin D (7-AAD; Invitrogen, Thermo Fisher Scientific, Cat# A1310) immediately before acquisition. The panel comprised CD11c, uPAR, CD371, ESAM, c-Kit, CD45, FcεR1α, CD126, CD56, CD115, Ly-6C, CD14, Sca-1, CD41, Gr-1, CD51, CD16/32, CD11b, EPCR, CD150, CD44, IL-33Rα and CD49a, acquired alongside the LARRY-EGFP barcode reporter. Panel design accounted for the EGFP reporter, and no antibody conjugate with substantially overlapping emission was assigned to that spectral region.

Stained samples, unstained controls, and single-stained compensation beads (Thermo Fisher Scientific, Cat# 01-2222-42) were acquired on a Sony ID7000 Spectral Cell Analyzer (Sony Biotechnology) equipped with five lasers (355, 405, 488, 561 and 637 nm) and 147 detectors, using ID7000 software version 2.1. A minimum of 50% of total volume was recorded per sample.

#### Spectral unmixing and quality control

Data were exported as Flow Cytometry Standard (FCS) 3.1 files. Spectral unmixing was performed in ID7000 software version 2.1, with autofluorescence extracted from an unstained sample and included as an additional unmixing parameter. Unmixing accuracy was verified by inspection of N-by-N plots across all fluorophore pairs. Outliers were removed by manual removal of high intensity signal per channel (high 0.05%). Removal of debris (FSC-A versus SSC-A), single-cell filtering (FSC-A versus FSC-H) and dead-cell exclusion (7-AAD) using manual gates; the gating strategy is shown in Figure S5C.

Gating, Logicle transformation and dimensionality reduction Unmixed FCS files were read as annotated data objects using Pytometry (version 0.1.6), and metadata were assigned as acquisition date, well of origin and instrument identifier read programmatically from the cytometer fcs files. Files were concatenated and marker labels renamed. The viability parameter was not retained as a clustering feature.

Each channel was transformed using the Logicle transformation implemented in pytometry.tl.normalize_logicle, Pytometry version 0.1.6. Transformation parameters were set manually per channel and applied identically to every sample across all conditions; the full parameter set is given in Table S5. The LARRY-EGFP reporter was acquired and transformed alongside the antibody channels but was excluded from the feature set used for dimensionality reduction and clustering, so that cells were grouped by surface phenotype rather than by transduction status.

Transformed data were processed in Scanpy (version 1.12) using pp.scale, principal component analysis (n_comps = 20) and neighbourhood graph construction (n_neighbors = 15), followed by UMAP with Scanpy default settings: min_dist = 0.5, spread = 1.0, random_state = 0. Clustering was performed with the Leiden algorithm ([leidenalg version 0.11.0], resolution = [0.8], random_state = 51) on a dataset downsampled to ∼100k cells, with each technical replicate contributing an equal number of cells (8,262 cells per replicate; 99,144 in total). Cluster-level cell type annotation was based on literature-defined surface marker expression profiles (Figure S1B) with expert curation.

#### scRNA-seq Library Preparation and LARRY Barcode Enrichment

Single-cell RNA sequencing (scRNA-seq) libraries were generated using 10x Genomics 3’ Gene expression reagents. To ensure sufficient sequencing depth for the barcode transcripts, LARRY adapter sequences were specifically enriched from the 10x cDNA templates using custom forward and reverse primers containing TruSeq and P5/P7 adapter sequences. Following PCR optimisation, amplified target products underwent double-sided SPRI bead purification, and library size distribution was validated using an Agilent TapeStation prior to Illumina sequencing.

#### Computational Analysis

scRNA-seq data were processed in Python using Scanpy. After quality control and Scrublet-based doublet removal, cells were normalised, log-transformed, and scaled. To prevent confounding effects of cell cycle, 368 cell cycle genes were excluded from the highly variable gene selection. Batch effects were corrected using Harmony^48^, and cells were clustered using the Leiden algorithm and visualised via UMAP^49,50^.

#### LARRY QC and Clonal Trajectory Mapping

LARRY barcodes were extracted from the barcode-enriched libraries using cbutools (https://github.com/Gottgens-lab/cbutools) and filtered on read and UMI support and Hamming distance. Cells with more than one barcode were excluded. Clonal trajectories were analysed with ChronoClone^27^. Control clones starting from HSC/HSPCs at day 0 were grouped into metaclones by multi-resolution consensus clustering of their cell-type composition over time, using silhouette scores to choose the clustering threshold and remove poorly fitting clones. Metaclones of fewer than 10 clones (MC13, MC17, MC18) were excluded. Treated clones were scored for similarity to their matched control metaclone, and the scores were Z-score standardised against control clones. Clones below Z = −1.282, or not recovered, were classified as TSA, and the rest as TST. Details are available at https://github.com/Gottgens-lab/Ribo_Inhib_LARRY_paper.

#### Day 0 Metaclone Differential Expression and Gene Module Scoring

Differential expression was tested between each of the 16 retained metaclones and all other day 0 cells in control HSC/HSPCs (n = 1,567 cells) using a two-sided Wilcoxon rank-sum test on log-normalised counts in Scanpy. Taking the top 50 ranked genes per metaclone yielded 519 unique genes (157 shared across ≥2 metaclones and 362 metaclone-specific; Table S2B and S2C), which were encoded as a binary presence/absence matrix. Metaclones were then clustered by Jaccard distance with Ward linkage. The dendrogram was cut into its three most separated branches, which defined Clusters 1 to 3 (Figure 2D and Table S2C). Figure 2D shows the log2 fold change of each metaclone against all other day 0 cells for its 50 top-ranked genes with a log2 fold change above 0.5. Module activity (Figure 2E) was scored on log-normalised day 0 counts using Scanpy’s score_genes (ctrl_size = 50, n_bins = 25, random_state = 0; undetected genes excluded) for three modules (with updated MGI symbols): a curated 24-gene HSC self-renewal signature (23 detected) compiled from published murine LT-HSC, dormancy, and MolO signatures^3,7,43^; the 97-gene cell-cycle signature of Tirosh et al.^51^ mapped to mouse orthologs; and a curated 35-gene ribosome biogenesis signature combining Gene Ontology rRNA-processing/biogenesis factors (GO:0042254, GO:0006364)^52^, snoRNA host genes (Gas5, Snhg1, Snhg5, Snhg8), and structural ribosomal protein genes. Scores were averaged per metaclone and compared across clusters with two-sided Mann–Whitney U tests. Full gene lists and code are available at https://github.com/Gottgens-lab/Ribo_Inhib_LARRY_paper.

#### TSA/TST classifier

The classifier was trained on control-arm HSC/HSPC cells from TSA and TST clones. Genes significant in at least 70% of 100 bootstrap differential-expression iterations (372 genes; two genes did not meet this criterion hence not included for classifier) were rank-normalised within each cell. These were used to fit an ElasticNet-penalised logistic regression (scikit-learn), which retained 59 genes. The TST score is the predicted probability of the TST class. Cells were called TSA-like (bottom 30%) or TST-like (top 10%) using percentile cut-offs at 70% label purity, applied within the HSC/HSPC compartment of each dataset. Mouse genes were mapped to human orthologs with MyGene.info. Groups were compared with two-sided Mann–Whitney U tests. Code and the trained model are available at https://github.com/Gottgens-lab/Ribo_Inhib_LARRY_paper.

## Code Availability

All codes are freely available at https://github.com/Gottgens-lab/Ribo_Inhib_LARRY_paper.

## Author Contribution

J.R-L performed experiments, data analysis and wrote the paper. H.H performed all data analysis and wrote the paper. M.L.R.H prepared and optimised LARRY infection protocols and reagents. I.K developed bioinformatic tools. O.B-N initiated the panel spectral flow cytometry. D.G.K oversaw culture optimisation. M.B supervised and performed computation analysis. All authors critically reviewed and approved the final manuscript. N.K.W and B.G conceived, conceptualized and supervised the study.

## Acknowledgements

Work in the Göttgens laboratory is supported by Wellcome (206328/Z/17/Z and 309075/Z/24/Z), Medical Research Council (MR/W031663/1) and Aging Biology Foundation. Myriam Haltalli is funded by a Sir Henry Wellcome Postdoctoral Fellowship (224055/Z/21/Z). This research was funded in whole, or in part, by the Wellcome Trust [203151/Z/16/Z, 203151/A/16/Z and 226795/Z/22/Z] and the UKRI Medical Research Council [MC_PC_17230]. Work in the Kent laboratory has been supported by European Research Council Starting Grant (ERC-2016-STG-715371), a Cancer Research UK Programme Foundation Award (DCRPGF\100008), an MRC-AMED joint award (MR/V005502/1), the UK Medical Research Council (MC_PC_21043; MR/Y011945/1), and Blood Cancer UK (24014). The Kent Laboratory is also supported by the National Institute for Care and Health Research Leeds Biomedical Research Centre (NIHR203331). For the purpose of open access, the author has applied a CC BY public copyright license to any Author Accepted Manuscript version arising from this submission.

## Declaration of generative AI and AI-assisted technologies in the manuscript preparation process

During the preparation of this work, the authors used Google Gemini and Claude Opus 5.5 in order to improve clarity and phrasing of the manuscript, review tables for consistency and potential manual errors and organise and clean up python code for GitHub repository submission. The authors reviewed and edited the output as needed and take full responsibility for the content of the published article.

## Notes

https://github.com/Gottgens-lab/Ribo_Inhib_LARRY_paper

### Competing Interest Statement

The authors have declared no competing interest.

