## Supplementary material for "Translation Stress Tolerance Shapes Haematopoietic Stem Cell Clonal Fitness": Table

### Key Resources Table

| REAGENT or RESOURCE | SOURCE | IDENTIFIER |
| --- | --- | --- |
| **Antibodies** | | |
| FITC anti-mouse CD45 (clone 30-F11), 500 ug | BioLegend | Cat# 103108; RRID:AB_312973 |
| APC anti-mouse CD48 (clone HM48-1), 100 ug | eBioscience, Thermo Fisher Scientific | Cat# 17-0481-82; RRID:AB_469408 |
| PE anti-mouse EPCR/CD201 (clone RMEPCR1560), 100 ug | STEMCELL Technologies | Cat# 60038PE; RRID:AB_3662621 |
| PE/Cyanine7 anti-mouse CD150/SLAM (clone TC15-12F12.2), 100 ug | BioLegend | Cat# 115914; RRID:AB_439797 |
| Alexa Fluor 350 anti-mouse CD11c (clone N418), 100 ug | R&D Systems | Cat# FAB69501U-100UG; RRID:AB_3652124 |
| Alexa Fluor 594 anti-mouse uPAR/CD87 (clone 109801), 100 ug | R&D Systems | Cat# FAB531T-100ug; RRID:AB_3650913 |
| Alexa Fluor 700 anti-mouse CD371/CLEC12A (clone 812303R), 100 ug | R&D Systems | Cat# FAB2950RN-100ug; RRID:AB_3648909 |
| BUV395 anti-mouse CD45 (clone 30-F11) | BD Biosciences | Cat# 564279; RRID:AB_2651134 |
| BUV496 anti-mouse FceR1a (clone MAR-1), 50 ug | BD Biosciences | Cat# 751763; RRID:AB_2875740 |
| BUV563 anti-mouse CD126 (clone D7715A7), 50 ug | BD Biosciences | Cat# 741296; RRID:AB_2870824 |
| BUV615 anti-mouse CD56 (clone 809220), 50 ug | BD Biosciences | Cat# 751046; RRID:AB_2875086 |
| BUV661 anti-mouse CD115 (clone AFS98), 50 ug | BD Biosciences | Cat# 750949; RRID:AB_2875030 |
| BUV737 anti-mouse Ly-6C (clone HK1.4.RMAB), 50 ug | BD Biosciences | Cat# 755201; RRID:AB_3687608 |
| BUV805 anti-mouse CD14 (clone SA14-2), 50 ug | BD Biosciences | Cat# 756780; RRID:AB_3688979 |
| BV421 anti-mouse Sca-1/Ly-6A/E (clone D7), 50 ug | BioLegend | Cat# 108128; RRID:AB_10898327 |
| BV510 anti-mouse CD41 (clone MWReg30), 50 ug | BD Biosciences | Cat# 740136; RRID:AB_2739892 |
| BV605 anti-mouse Gr-1/Ly-6G-Ly-6C (clone RB6-8C5), 50 ug | BioLegend | Cat# 108440; RRID:AB_2563311 |
| BV650 anti-mouse CD51 (clone RMV-7), 50 ug | BD Biosciences | Cat# 740546; RRID:AB_2870640 |
| BV711 anti-mouse CD16/32 (clone 93), 50 ug | BioLegend | Cat# 101337; RRID:AB_2565637 |
| BV785 anti-mouse/human CD11b (clone M1/70), 50 ug | BioLegend | Cat# 101243; RRID:AB_2561373 |
| APC anti-mouse ESAM (clone 1G8/ESAM), 25 ug | BioLegend | Cat# 136207; RRID:AB_2101658 |
| APC/Cyanine7 anti-mouse c-Kit/CD117 (clone 2B8), 100 ug | BioLegend | Cat# 105826; RRID:AB_1626278 |
| RB545 anti-mouse CD44 (clone IM7), 50 ug | BD Biosciences | Cat# 756642; RRID:AB_3688852 |
| RB613 anti-mouse IL-33Ra/ST2 (clone U29-93), 50 ug | BD Biosciences | Cat# 759421; RRID:AB_3691507 |
| RB780 anti-mouse CD49a (clone Ha31/8), 50 ug | BD Biosciences | Cat# 755334; RRID:AB_3687737 |
| **Bacterial and virus strains** | | |
| LARRY lentiviral barcode library (v1, EGFP) | Addgene | Cat# 140024; RRID:Addgene_140024 |
| **Chemicals, peptides, and recombinant proteins** | | |
| 7-Aminoactinomycin D (7-AAD), 1 mg | Invitrogen, Thermo Fisher Scientific | Cat# A1310 |
| Ammonium chloride solution, 100 mL | STEMCELL Technologies | Cat# 07850 |
| DPBS, without calcium and magnesium | Invitrogen, Thermo Fisher Scientific | Cat# 14190169 |
| Ham's F-12 Nutrient Mix, with L-glutamine and phenol red, 500 mL | Gibco, Thermo Fisher Scientific | Cat# 21765037 |
| Insulin-Transferrin-Selenium-Ethanolamine (ITS-X), 100X, 10 mL | Gibco, Thermo Fisher Scientific | Cat# 51500056 |
| Penicillin-Streptomycin-Glutamine, 100X, 100 mL | Gibco, Thermo Fisher Scientific | Cat# 10378016 |
| HEPES, 1 M buffer solution, 20 mL | Gibco, Thermo Fisher Scientific | Cat# 15630049 |
| Water for Injection (WFI) for cell culture, 500 mL | Gibco, Thermo Fisher Scientific | Cat# A1287301 |
| Poly(vinyl alcohol), 87-90% hydrolyzed, avg mol wt 30,000-70,000, 250 g | Sigma-Aldrich | Cat# P8136 |
| Animal-Free Recombinant Murine TPO, 1 mg | PeproTech | Cat# AF-315-14 |
| Animal-Free Recombinant Murine SCF, 100 ug | PeproTech | Cat# AF-250-03 |
| Anisomycin from Streptomyces griseolus, >=98% (HPLC) | Sigma-Aldrich | Cat# A9789; CAS 22862-76-6 |
| Emetine hydrochloride hydrate, 25 mg | Cayman Chemical, supplied by Cambridge Bioscience | Cat# 21048 (Cayman); Cambridge Bioscience Cat# 21048-25mg-CAY |
| Dimethyl sulfoxide, Hybri-Max, sterile-filtered, 0.2 um, 5 x 5 mL | Sigma-Aldrich | Cat# D2653-5X5ML |
| DMEM, high glucose, for lentiviral production | Sigma-Aldrich | Cat# D6429 |
| Foetal bovine serum, for lentiviral production only | Corning | Cat# 35-079-CV |
| L-glutamine, 100X, for lentiviral production | Thermo Fisher Scientific | Cat# 25030081 |
| Penicillin-Streptomycin, 100X, for lentiviral production | Sigma-Aldrich | Cat# P4333 |
| StemSpan SFEM, for lentiviral resuspension | STEMCELL Technologies | Cat# 09650 |
| **Critical commercial assays** | | |
| EasySep Mouse Hematopoietic Progenitor Cell Isolation Kit, 1 x 10^9 cells | STEMCELL Technologies | Cat# 19856 |
| UltraComp eBeads single-stain compensation beads | Thermo Fisher Scientific | Cat# 01-2222-42 |
| TransIT-Lentivirus Transfection System | Mirus Bio | Cat# MIR 6600 |
| Chromium Next GEM Single Cell 3' Gene Expression kit, V3.1 | 10x Genomics | |
| **Deposited data** | | |
| Single-cell RNA sequencing data | This paper | GEO: GSE341721 |
| LARRY barcode sequencing data | This paper | GEO: GSE341721 |
| Processed AnnData objects: full_larry_data.h5ad (198,845 cells), chronoclone_proces[illegible] | This paper | https://github.com/Gottgens-lab/Ribo_Inhib_LARRY_paper |
| TST/TSA classifier: tsa_tst_classiffier.pkl | This paper | https://github.com/Gottgens-lab/Ribo_Inhib_LARRY_paper |
| Mouse haematopoietic landscape scRNA-seq (Dahlin atlas) | Dahlin et al. https://doi.org/10.1182/blood-2017-12-821413 | GEO: GSE107727 |
| Diamond-Blackfan anaemia bone marrow progenitor scRNA-seq | Iskander et al. https://doi.org/10.1126/scitranslmed.abf0113 | GEO: GSE156441 |
| Genotyping of Transcriptomes (GoT) of CALR-mutant myeloproliferative neoplasm | Nam et al. https://doi.org/10.1038/s41586-019-1367-0 | GEO: GSE117826 |
| Single-cell indexed RNA-seq of human haematopoietic stem and progenitor cells | Velten et al. https://doi.org/10.1038/ncb3493 | GEO: GSE75478 |
| Human CD34+ single-cell atlas across the human lifespan | Ly et al. https://doi.org/10.64898/2026.03.04.709254 | GEO: GSE247738 |
| Calr-mutant mouse pre-leukaemia integrated scRNA-seq | Isobe et al. https://doi.org/10.1016/j.xgen.2023.100426 | GEO: GSE227026 |
| **Experimental models: Cell lines** | | |
| Human: HEK293T, used for lentiviral packaging and titration | Cambridge Stem Cell Institute, Tissue Culture Core facility | RRID:CVCL_0063 |
| **Experimental models: Organisms/strains** | | |
| Mouse: C57BL/6J, bred in house, 8 to 12 weeks | Bred in house; original source Charles River | RRID:IMSR_JAX:000664 |
| **Oligonucleotides** | | |
| LARRY barcode enrichment primers, forward and reverse, with TruSeq and P5/P7 ada[illegible] | This paper | see Table S6 |
| **Recombinant DNA** | | |
| LARRY barcode library | Addgene | Cat# 140024; RRID:Addgene_140024 |
| psPAX2 lentiviral packaging plasmid | Addgene | Cat# 12260; RRID:Addgene_12260 |
| pMD2.G lentiviral envelope plasmid | Addgene | Cat# 12259; RRID:Addgene_12259 |
| **Software and algorithms** | | |
| ID7000 software, version 2.1 | Sony Biotechnology | N/A |
| BD FACS Sortware, version 1.2.0.142 | BD Biosciences | N/A |
| Pytometry, version 0.1.6 | Buettner lab | https://github.com/buettnerlab/pytometry |
| Scanpy, version 1.9 | Theis lab | https://scanpy.readthedocs.io; RRID:SCR_018139 |
| leidenalg, version 0.11.0 | Traag | https://github.com/vtraag/leidenalg |
| Scrublet, version [ 0.2.3] | Klein lab | https://github.com/swolock/scrublet; RRID:SCR_018098 |
| Harmony (harmonypy), version 0.0.10 | Raychaudhuri lab | https://github.com/slowkow/harmonypy |
| scikit-learn, version 1.3.2 | scikit-learn developers | https://scikit-learn.org; RRID:SCR_002577 |
| UMAP, version 0.5.7 | McInnes and Healy | https://github.com/lmcinnes/umap |
| MyGene.info | Su lab | https://mygene.info; RRID:SCR_021183 |
| cbutools | This paper | https://github.com/Gottgens-lab/cbutools |
| ChronoClone, version 0.1.0 | This paper | https://github.com/Gottgens-lab/ChronoClone |
| Cell Ranger, version 7.1.0 | 10x Genomics | RRID:SCR_017344 |
| Python, version 3.12 | Python Software Foundation | https://www.python.org; RRID:SCR_008394 |
| Analysis code for this study | This paper | https://github.com/Gottgens-lab/Ribo_Inhib_LARRY_paper |
| **Other** | | |
| BD Influx cell sorter, 100 um nozzle, purity mode | BD Biosciences | N/A |
| Sony ID7000 Spectral Cell Analyzer, 5 lasers (355, 405, 488, 561, 637 nm), 147 detec[illegible] | Sony Biotechnology | N/A |
| Agilent TapeStation 4200 | Agilent Technologies | N/A |
| Illumina sequencer, NovaSeq X and read configuration 28:10:10:90 | Illumina | N/A |
| Corning BioCoat human fibronectin 96-well flat-bottom plate, 0.32 cm2 per well | Corning | Cat# 354409 |
| V-bottom 96-well plates | Greiner Bio-One | Cat# 651261 |
| EASYstrainer cell sieve for 50 mL tubes, 70 um mesh, blue, sterile, 50 pack | Greiner Bio-One | Cat# 542070 |
| CellTrics filters, 50 um, yellow, NON-STERILE, 250 pack | Sysmex, supplied by Wolf Labs | Cat# 04-0042-2317 |

**Table S1 | Cells and LARRY barcodes recovered**

| Post QC (cell #) | Post Barcode QC (cell #) | Post Barcode QC (barcodes) | Post Track Filter (barcodes) |
| --- | --- | --- | --- |
| 109,000 | 82,615 | 2,735 | 392 |

**Table S2A | Metaclones per cluster, related to Figure 2D**

| Cluster | Colour in Figure 2 | Metaclones, left to right in Figure 2D | Number of metaclones | Note |
| --- | --- | --- | --- | --- |
| Cluster 1 | Pink | 5, 9, 10, 14, 16 | 5 | |
| Cluster 2 | Grey | 0, 2, 3, 4 | 4 | |
| Cluster 3 | Orange | 1, 6, 11, 12, 7, 8, 15 | 7 | Metaclones 7, 8 and 15 were isolated at the dendrogram cut and merged into this cluster |

**Table S2B | Gene per gene signature, related to Figure 2E.**

| | | | | | | | | |
|---|---|---|---|---|---|---|---|---|
| Self-renewal | Hlf | Mecom | Mllt3 | Pbx1 | Lmo2 | Gfi1 | Bmi1 | Mpl |
| | Ndn | Procr | Fgd5 | Ly6a | Slamf1 | Hoxb5 | Vwf | Gprc5c |
| | Pdzk1ip1 | Trim47 | Clec1a | Neo1 | Sult1a1 | Sqor | Ramp2 | Gimap1 |
| Cell cycle | Mcm5 | Pcna | Tyms | Fen1 | Mcm2 | Mcm4 | Rrm1 | Ung |
| | Gins2 | Mcm6 | Cdca7 | Dtl | Prim1 | Uhrf1 | Cenpu | Hells |
| | Rfc2 | Rpa2 | Nasp | Rad51ap1 | Gmnn | Wdr76 | Slbp | Ccne2 |
| | Ubr7 | Pold3 | Msh2 | Atad2 | Rad51 | Rrm2 | Cdc45 | Cdc6 |
| | Exo1 | Tipin | Dscc1 | Blm | Casp8ap2 | Usp1 | Clspn | Pola1 |
| | Chaf1b | Brip1 | E2f8 | Hmgb2 | Cdk1 | Nusap1 | Ube2c | Birc5 |
| | Tpx2 | Top2a | Ndc80 | Cks2 | Nuf2 | Cks1b | Mki67 | Tmpo |
| | Cenpf | Tacc3 | Pimreg | Smc4 | Ccnb2 | Ckap2l | Ckap2 | Aurkb |
| | Bub1 | Kif11 | Anp32e | Tubb4b | Gtse1 | Kif20b | Hjurp | Cdca3 |
| | Jpt1 | Cdc20 | Ttk | Cdc25c | Kif2c | Rangap1 | Ncapd2 | Dlgap5 |
| | Cdca2 | Cdca8 | Ect2 | Kif23 | Hmmr | Aurka | Psrc1 | Anln |
| | Lbr | Ckap5 | Cenpe | Ctcf | Nek2 | G2e3 | Gas2l3 | Cbx5 |
| | Cenpa | | | | | | | |
| Ribosome biogenesis | Ncl | Fbl | Nop56 | Nop58 | Ddx21 | Gnl3 | Nifk | Bop1 |
| | Pes1 | Wdr12 | Rrp9 | Rrs1 | Nip7 | Las1l | Utp14a | Wdr3 |
| | Npm1 | Gas5 | Snhg1 | Snhg5 | Snhg8 | Rpl3 | Rpl4 | Rpl5 |
| | Rpl7 | Rpl11 | Rpl13a | Rpl23 | Rpl30 | Rps3 | Rps6 | Rps9 |
| | Rps14 | Rps19 | Rps24 | | | | | |

footnote: Muc13 was removed from the list, it does not belong to any of the above signatures.
footnote: Gprc5c was absent and removed

**Table S2C | Detailed gene list used for the signature scores in Figure 2E**

| Signature | Gene group | Gene (mouse symbol) | Also known as | Reason for inclusion | Reference |
| --- | --- | --- | --- | --- | --- |
| Self-renewal | HSC regulator | Hlf | | Transcription factor strongly expressed in HSCs; maintains HSC quiescence and the HSC pool during regeneration | Komorowska et al., 2017 (https://doi.org/10.1016/j.celrep.2017.11.084) |
| Self-renewal | HSC regulator | Mecom | Evi1 | Expression marks cells with long-term multilineage repopulating activity; required for HSC self-renewal | Kataoka et al., 2011 (https://doi.org/10.1084/jem.20110447) |
| Self-renewal | HSC regulator | Mllt3 | Af9 | Enriched in HSCs; governs human HSC self-renewal and engraftment; also a MolO gene | Calvanese et al., 2019 (https://doi.org/10.1038/s41586-019-1790-2); Wilson et al., 2015 (https://doi.org/10.1016/j.stem.2015.04.004) |
| Self-renewal | HSC regulator | Pbx1 | | Maintains LT-HSC self-renewal by preserving quiescence | Ficara et al., 2008 (https://doi.org/10.1016/j.stem.2008.03.004) |
| Self-renewal | HSC regulator | Lmo2 | | Required for adult haematopoiesis | Yamada et al., 1998 (https://doi.org/10.1073/pnas.95.7.3890) |
| Self-renewal | HSC regulator | Gfi1 | Gfi-1 | Restricts HSC proliferation and preserves HSC function | Hock et al., 2004 (https://doi.org/10.1038/nature02994) |
| Self-renewal | HSC regulator | Bmi1 | Bmi-1, Pcgf4 | Required to maintain adult self-renewing HSCs | Park et al., 2003 (https://doi.org/10.1038/nature01587) |
| Self-renewal | HSC regulator | Mpl | c-Mpl, CD110, thrombopoietin receptor | Thrombopoietin receptor; MPL+ LT-HSCs are quiescent | Yoshihara et al., 2007 (https://pubmed.ncbi.nlm.nih.gov/18371409/) |
| Self-renewal | HSC regulator | Ndn | Necdin | p53 target gene that promotes HSC quiescence | Asai et al., 2012 (https://doi.org/10.1182/blood-2011-11-393983) |
| Self-renewal | HSC marker (surface or reporter) | Procr | EPCR, CD201 | Marks HSCs in adult bone marrow; part of the ESLAM sort used in this study; also a MolO gene | Balazs et al., 2006 (https://doi.org/10.1182/blood-2005-06-2249); Kent et al., 2009 (https://doi.org/10.1182/blood-2008-12-192054); Wilson et al., 2015 (https://doi.org/10.1016/j.stem.2015.04.004) |
| Self-renewal | HSC marker (surface or reporter) | Fgd5 | | HSC-restricted expression; reporter marks HSCs | Gazit et al., 2014 (https://doi.org/10.1084/jem.20130428) |
| Self-renewal | HSC marker (surface or reporter) | Ly6a | Sca-1 | Surface marker used to purify HSCs; also a MolO gene | Spangrude et al., 1988 (https://doi.org/10.1126/science.2898810); Wilson et al., 2015 (https://doi.org/10.1016/j.stem.2015.04.004) |
| Self-renewal | HSC marker (surface or reporter) | Slamf1 | CD150 | SLAM family marker of HSCs; part of the ESLAM sort used in this study | Kiel et al., 2005 (https://doi.org/10.1016/j.cell.2005.05.026); Kent et al., 2009 (https://doi.org/10.1182/blood-2008-12-192054) |
| Self-renewal | HSC marker (surface or reporter) | Hoxb5 | Hox-2.1 | Reporter expression marks long-term HSCs | Chen et al., 2016 (https://doi.org/10.1038/nature16943) |
| Self-renewal | HSC marker (surface or reporter) | Vwf | von Willebrand factor | Marks platelet-biased HSCs at the apex of the HSC hierarchy; also a MolO gene | Sanjuan-Pla et al., 2013 (https://doi.org/10.1038/nature12495); Wilson et al., 2015 (https://doi.org/10.1016/j.stem.2015.04.004) |
| Self-renewal | HSC marker (surface or reporter) | Gprc5c | | Reporter marks dormant HSCs | Cabezas-Wallscheid et al., 2017 (https://doi.org/10.1016/j.cell.2017.04.018) |
| Self-renewal | HSC-enriched gene | Pdzk1ip1 | Map17 | MolO gene: expression positively correlated with the HSC score in single-cell data | Wilson et al., 2015 (https://doi.org/10.1016/j.stem.2015.04.004) |
| Self-renewal | HSC-enriched gene | Trim47 | | MolO gene: expression positively correlated with the HSC score in single-cell data | Wilson et al., 2015 (https://doi.org/10.1016/j.stem.2015.04.004) |
| Self-renewal | HSC-enriched gene | Clec1a | | HSC-restricted expression within the haematopoietic system | Gazit et al., 2014 (https://doi.org/10.1084/jem.20130428) |
| Self-renewal | HSC-enriched gene | Neo1 | Neogenin | MolO gene: expression positively correlated with the HSC score in single-cell data | Wilson et al., 2015 (https://doi.org/10.1016/j.stem.2015.04.004) |
| Self-renewal | HSC-enriched gene | Sult1a1 | | HSC-restricted expression within the haematopoietic system; also a MolO gene | Gazit et al., 2014 (https://doi.org/10.1084/jem.20130428); Wilson et al., 2015 (https://doi.org/10.1016/j.stem.2015.04.004) |
| Self-renewal | HSC-enriched gene | Sqor | Sqrdl | MolO gene: expression positively correlated with the HSC score in single-cell data | Wilson et al., 2015 (https://doi.org/10.1016/j.stem.2015.04.004) |
| Self-renewal | HSC-enriched gene | Ramp2 | | MolO gene: expression positively correlated with the HSC score in single-cell data | Wilson et al., 2015 (https://doi.org/10.1016/j.stem.2015.04.004) |
| Self-renewal | HSC-enriched gene | Gimap1 | | MolO gene: expression positively correlated with the HSC score in single-cell data | Wilson et al., 2015 (https://doi.org/10.1016/j.stem.2015.04.004) |
| Cell cycle | S phase | Mcm5 | | S-phase gene of the Tirosh et al. cell-cycle signature | Tirosh et al., 2016 (https://doi.org/10.1126/science.aad0501) |
| Cell cycle | S phase | Pcna | | S-phase gene of the Tirosh et al. cell-cycle signature | Tirosh et al., 2016 (https://doi.org/10.1126/science.aad0501) |
| Cell cycle | S phase | Tyms | | S-phase gene of the Tirosh et al. cell-cycle signature | Tirosh et al., 2016 (https://doi.org/10.1126/science.aad0501) |
| Cell cycle | S phase | Fen1 | | S-phase gene of the Tirosh et al. cell-cycle signature | Tirosh et al., 2016 (https://doi.org/10.1126/science.aad0501) |
| Cell cycle | S phase | Mcm2 | | S-phase gene of the Tirosh et al. cell-cycle signature | Tirosh et al., 2016 (https://doi.org/10.1126/science.aad0501) |
| Cell cycle | S phase | Mcm4 | | S-phase gene of the Tirosh et al. cell-cycle signature | Tirosh et al., 2016 (https://doi.org/10.1126/science.aad0501) |
| Cell cycle | S phase | Rrm1 | | S-phase gene of the Tirosh et al. cell-cycle signature | Tirosh et al., 2016 (https://doi.org/10.1126/science.aad0501) |
| Cell cycle | S phase | Ung | | S-phase gene of the Tirosh et al. cell-cycle signature | Tirosh et al., 2016 (https://doi.org/10.1126/science.aad0501) |
| Cell cycle | S phase | Gins2 | | S-phase gene of the Tirosh et al. cell-cycle signature | Tirosh et al., 2016 (https://doi.org/10.1126/science.aad0501) |
| Cell cycle | S phase | Mcm6 | | S-phase gene of the Tirosh et al. cell-cycle signature | Tirosh et al., 2016 (https://doi.org/10.1126/science.aad0501) |
| Cell cycle | S phase | Cdca7 | | S-phase gene of the Tirosh et al. cell-cycle signature | Tirosh et al., 2016 (https://doi.org/10.1126/science.aad0501) |
| Cell cycle | S phase | Dtl | | S-phase gene of the Tirosh et al. cell-cycle signature | Tirosh et al., 2016 (https://doi.org/10.1126/science.aad0501) |
| Cell cycle | S phase | Prim1 | | S-phase gene of the Tirosh et al. cell-cycle signature | Tirosh et al., 2016 (https://doi.org/10.1126/science.aad0501) |
| Cell cycle | S phase | Uhrf1 | | S-phase gene of the Tirosh et al. cell-cycle signature | Tirosh et al., 2016 (https://doi.org/10.1126/science.aad0501) |
| Cell cycle | S phase | Cenpu | Mlf1ip (MLF1IP in the source list) | S-phase gene of the Tirosh et al. cell-cycle signature | Tirosh et al., 2016 (https://doi.org/10.1126/science.aad0501) |
| Cell cycle | S phase | Hells | | S-phase gene of the Tirosh et al. cell-cycle signature | Tirosh et al., 2016 (https://doi.org/10.1126/science.aad0501) |
| Cell cycle | S phase | Rfc2 | | S-phase gene of the Tirosh et al. cell-cycle signature | Tirosh et al., 2016 (https://doi.org/10.1126/science.aad0501) |
| Cell cycle | S phase | Rpa2 | | S-phase gene of the Tirosh et al. cell-cycle signature | Tirosh et al., 2016 (https://doi.org/10.1126/science.aad0501) |
| Cell cycle | S phase | Nasp | | S-phase gene of the Tirosh et al. cell-cycle signature | Tirosh et al., 2016 (https://doi.org/10.1126/science.aad0501) |
| Cell cycle | S phase | Rad51ap1 | | S-phase gene of the Tirosh et al. cell-cycle signature | Tirosh et al., 2016 (https://doi.org/10.1126/science.aad0501) |
| Cell cycle | S phase | Gmnn | | S-phase gene of the Tirosh et al. cell-cycle signature | Tirosh et al., 2016 (https://doi.org/10.1126/science.aad0501) |
| Cell cycle | S phase | Wdr76 | | S-phase gene of the Tirosh et al. cell-cycle signature | Tirosh et al., 2016 (https://doi.org/10.1126/science.aad0501) |
| Cell cycle | S phase | Slbp | | S-phase gene of the Tirosh et al. cell-cycle signature | Tirosh et al., 2016 (https://doi.org/10.1126/science.aad0501) |
| Cell cycle | S phase | Ccne2 | | S-phase gene of the Tirosh et al. cell-cycle signature | Tirosh et al., 2016 (https://doi.org/10.1126/science.aad0501) |
| Cell cycle | S phase | Ubr7 | | S-phase gene of the Tirosh et al. cell-cycle signature | Tirosh et al., 2016 (https://doi.org/10.1126/science.aad0501) |
| Cell cycle | S phase | Pold3 | | S-phase gene of the Tirosh et al. cell-cycle signature | Tirosh et al., 2016 (https://doi.org/10.1126/science.aad0501) |
| Cell cycle | S phase | Msh2 | | S-phase gene of the Tirosh et al. cell-cycle signature | Tirosh et al., 2016 (https://doi.org/10.1126/science.aad0501) |
| Cell cycle | S phase | Atad2 | | S-phase gene of the Tirosh et al. cell-cycle signature | Tirosh et al., 2016 (https://doi.org/10.1126/science.aad0501) |
| Cell cycle | S phase | Rad51 | | S-phase gene of the Tirosh et al. cell-cycle signature | Tirosh et al., 2016 (https://doi.org/10.1126/science.aad0501) |
| Cell cycle | S phase | Rrm2 | | S-phase gene of the Tirosh et al. cell-cycle signature | Tirosh et al., 2016 (https://doi.org/10.1126/science.aad0501) |
| Cell cycle | S phase | Cdc45 | | S-phase gene of the Tirosh et al. cell-cycle signature | Tirosh et al., 2016 (https://doi.org/10.1126/science.aad0501) |
| Cell cycle | S phase | Cdc6 | | S-phase gene of the Tirosh et al. cell-cycle signature | Tirosh et al., 2016 (https://doi.org/10.1126/science.aad0501) |
| Cell cycle | S phase | Exo1 | | S-phase gene of the Tirosh et al. cell-cycle signature | Tirosh et al., 2016 (https://doi.org/10.1126/science.aad0501) |
| Cell cycle | S phase | Tipin | | S-phase gene of the Tirosh et al. cell-cycle signature | Tirosh et al., 2016 (https://doi.org/10.1126/science.aad0501) |
| Cell cycle | S phase | Dscc1 | | S-phase gene of the Tirosh et al. cell-cycle signature | Tirosh et al., 2016 (https://doi.org/10.1126/science.aad0501) |
| Cell cycle | S phase | Blm | | S-phase gene of the Tirosh et al. cell-cycle signature | Tirosh et al., 2016 (https://doi.org/10.1126/science.aad0501) |
| Cell cycle | S phase | Casp8ap2 | | S-phase gene of the Tirosh et al. cell-cycle signature | Tirosh et al., 2016 (https://doi.org/10.1126/science.aad0501) |
| Cell cycle | S phase | Usp1 | | S-phase gene of the Tirosh et al. cell-cycle signature | Tirosh et al., 2016 (https://doi.org/10.1126/science.aad0501) |
| Cell cycle | S phase | Clspn | | S-phase gene of the Tirosh et al. cell-cycle signature | Tirosh et al., 2016 (https://doi.org/10.1126/science.aad0501) |
| Cell cycle | S phase | Pola1 | | S-phase gene of the Tirosh et al. cell-cycle signature | Tirosh et al., 2016 (https://doi.org/10.1126/science.aad0501) |
| Cell cycle | S phase | Chaf1b | | S-phase gene of the Tirosh et al. cell-cycle signature | Tirosh et al., 2016 (https://doi.org/10.1126/science.aad0501) |
| Cell cycle | S phase | Brip1 | | S-phase gene of the Tirosh et al. cell-cycle signature | Tirosh et al., 2016 (https://doi.org/10.1126/science.aad0501) |
| Cell cycle | S phase | E2f8 | | S-phase gene of the Tirosh et al. cell-cycle signature | Tirosh et al., 2016 (https://doi.org/10.1126/science.aad0501) |
| Cell cycle | G2/M | Hmgb2 | | G2/M gene of the Tirosh et al. cell-cycle signature | Tirosh et al., 2016 (https://doi.org/10.1126/science.aad0501) |
| Cell cycle | G2/M | Cdk1 | | G2/M gene of the Tirosh et al. cell-cycle signature | Tirosh et al., 2016 (https://doi.org/10.1126/science.aad0501) |
| Cell cycle | G2/M | Nusap1 | | G2/M gene of the Tirosh et al. cell-cycle signature | Tirosh et al., 2016 (https://doi.org/10.1126/science.aad0501) |
| Cell cycle | G2/M | Ube2c | | G2/M gene of the Tirosh et al. cell-cycle signature | Tirosh et al., 2016 (https://doi.org/10.1126/science.aad0501) |
| Cell cycle | G2/M | Birc5 | | G2/M gene of the Tirosh et al. cell-cycle signature | Tirosh et al., 2016 (https://doi.org/10.1126/science.aad0501) |
| Cell cycle | G2/M | Tpx2 | | G2/M gene of the Tirosh et al. cell-cycle signature | Tirosh et al., 2016 (https://doi.org/10.1126/science.aad0501) |
| Cell cycle | G2/M | Top2a | | G2/M gene of the Tirosh et al. cell-cycle signature | Tirosh et al., 2016 (https://doi.org/10.1126/science.aad0501) |
| Cell cycle | G2/M | Ndc80 | | G2/M gene of the Tirosh et al. cell-cycle signature | Tirosh et al., 2016 (https://doi.org/10.1126/science.aad0501) |
| Cell cycle | G2/M | Cks2 | | G2/M gene of the Tirosh et al. cell-cycle signature | Tirosh et al., 2016 (https://doi.org/10.1126/science.aad0501) |
| Cell cycle | G2/M | Nuf2 | | G2/M gene of the Tirosh et al. cell-cycle signature | Tirosh et al., 2016 (https://doi.org/10.1126/science.aad0501) |
| Cell cycle | G2/M | Cks1b | | G2/M gene of the Tirosh et al. cell-cycle signature | Tirosh et al., 2016 (https://doi.org/10.1126/science.aad0501) |
| Cell cycle | G2/M | Mki67 | | G2/M gene of the Tirosh et al. cell-cycle signature | Tirosh et al., 2016 (https://doi.org/10.1126/science.aad0501) |
| Cell cycle | G2/M | Tmpo | | G2/M gene of the Tirosh et al. cell-cycle signature | Tirosh et al., 2016 (https://doi.org/10.1126/science.aad0501) |
| Cell cycle | G2/M | Cenpf | | G2/M gene of the Tirosh et al. cell-cycle signature | Tirosh et al., 2016 (https://doi.org/10.1126/science.aad0501) |
| Cell cycle | G2/M | Tacc3 | | G2/M gene of the Tirosh et al. cell-cycle signature | Tirosh et al., 2016 (https://doi.org/10.1126/science.aad0501) |
| Cell cycle | G2/M | Pimreg | Fam64a (FAM64A in the source list) | G2/M gene of the Tirosh et al. cell-cycle signature | Tirosh et al., 2016 (https://doi.org/10.1126/science.aad0501) |
| Cell cycle | G2/M | Smc4 | | G2/M gene of the Tirosh et al. cell-cycle signature | Tirosh et al., 2016 (https://doi.org/10.1126/science.aad0501) |
| Cell cycle | G2/M | Ccnb2 | | G2/M gene of the Tirosh et al. cell-cycle signature | Tirosh et al., 2016 (https://doi.org/10.1126/science.aad0501) |
| Cell cycle | G2/M | Ckap2l | | G2/M gene of the Tirosh et al. cell-cycle signature | Tirosh et al., 2016 (https://doi.org/10.1126/science.aad0501) |
| Cell cycle | G2/M | Ckap2 | | G2/M gene of the Tirosh et al. cell-cycle signature | Tirosh et al., 2016 (https://doi.org/10.1126/science.aad0501) |
| Cell cycle | G2/M | Aurkb | | G2/M gene of the Tirosh et al. cell-cycle signature | Tirosh et al., 2016 (https://doi.org/10.1126/science.aad0501) |
| Cell cycle | G2/M | Bub1 | | G2/M gene of the Tirosh et al. cell-cycle signature | Tirosh et al., 2016 (https://doi.org/10.1126/science.aad0501) |
| Cell cycle | G2/M | Kif11 | | G2/M gene of the Tirosh et al. cell-cycle signature | Tirosh et al., 2016 (https://doi.org/10.1126/science.aad0501) |

| | | | | | |
|---|---|---|---|---|---|
| Cell cycle | G2/M | Anp32e | | G2/M gene of the Tirosh et al. cell-cycle signature | Tirosh et al., 2016 (https://doi.org/10.1126/science.aad0501) |
| Cell cycle | G2/M | Tubb4b | | G2/M gene of the Tirosh et al. cell-cycle signature | Tirosh et al., 2016 (https://doi.org/10.1126/science.aad0501) |
| Cell cycle | G2/M | Gtse1 | | G2/M gene of the Tirosh et al. cell-cycle signature | Tirosh et al., 2016 (https://doi.org/10.1126/science.aad0501) |
| Cell cycle | G2/M | Kif20b | | G2/M gene of the Tirosh et al. cell-cycle signature | Tirosh et al., 2016 (https://doi.org/10.1126/science.aad0501) |
| Cell cycle | G2/M | Hjurp | | G2/M gene of the Tirosh et al. cell-cycle signature | Tirosh et al., 2016 (https://doi.org/10.1126/science.aad0501) |
| Cell cycle | G2/M | Cdca3 | | G2/M gene of the Tirosh et al. cell-cycle signature | Tirosh et al., 2016 (https://doi.org/10.1126/science.aad0501) |
| Cell cycle | G2/M | Jpt1 | Hn1 (HN1 in the source list) | G2/M gene of the Tirosh et al. cell-cycle signature | Tirosh et al., 2016 (https://doi.org/10.1126/science.aad0501) |
| Cell cycle | G2/M | Cdc20 | | G2/M gene of the Tirosh et al. cell-cycle signature | Tirosh et al., 2016 (https://doi.org/10.1126/science.aad0501) |
| Cell cycle | G2/M | Ttk | | G2/M gene of the Tirosh et al. cell-cycle signature | Tirosh et al., 2016 (https://doi.org/10.1126/science.aad0501) |
| Cell cycle | G2/M | Cdc25c | | G2/M gene of the Tirosh et al. cell-cycle signature | Tirosh et al., 2016 (https://doi.org/10.1126/science.aad0501) |
| Cell cycle | G2/M | Kif2c | | G2/M gene of the Tirosh et al. cell-cycle signature | Tirosh et al., 2016 (https://doi.org/10.1126/science.aad0501) |
| Cell cycle | G2/M | Rangap1 | | G2/M gene of the Tirosh et al. cell-cycle signature | Tirosh et al., 2016 (https://doi.org/10.1126/science.aad0501) |
| Cell cycle | G2/M | Ncapd2 | | G2/M gene of the Tirosh et al. cell-cycle signature | Tirosh et al., 2016 (https://doi.org/10.1126/science.aad0501) |
| Cell cycle | G2/M | Dlgap5 | | G2/M gene of the Tirosh et al. cell-cycle signature | Tirosh et al., 2016 (https://doi.org/10.1126/science.aad0501) |
| Cell cycle | G2/M | Cdca2 | | G2/M gene of the Tirosh et al. cell-cycle signature | Tirosh et al., 2016 (https://doi.org/10.1126/science.aad0501) |
| Cell cycle | G2/M | Cdca8 | | G2/M gene of the Tirosh et al. cell-cycle signature | Tirosh et al., 2016 (https://doi.org/10.1126/science.aad0501) |
| Cell cycle | G2/M | Ect2 | | G2/M gene of the Tirosh et al. cell-cycle signature | Tirosh et al., 2016 (https://doi.org/10.1126/science.aad0501) |
| Cell cycle | G2/M | Kif23 | | G2/M gene of the Tirosh et al. cell-cycle signature | Tirosh et al., 2016 (https://doi.org/10.1126/science.aad0501) |
| Cell cycle | G2/M | Hmmr | | G2/M gene of the Tirosh et al. cell-cycle signature | Tirosh et al., 2016 (https://doi.org/10.1126/science.aad0501) |
| Cell cycle | G2/M | Aurka | | G2/M gene of the Tirosh et al. cell-cycle signature | Tirosh et al., 2016 (https://doi.org/10.1126/science.aad0501) |
| Cell cycle | G2/M | Psrc1 | | G2/M gene of the Tirosh et al. cell-cycle signature | Tirosh et al., 2016 (https://doi.org/10.1126/science.aad0501) |
| Cell cycle | G2/M | Anln | | G2/M gene of the Tirosh et al. cell-cycle signature | Tirosh et al., 2016 (https://doi.org/10.1126/science.aad0501) |
| Cell cycle | G2/M | Lbr | | G2/M gene of the Tirosh et al. cell-cycle signature | Tirosh et al., 2016 (https://doi.org/10.1126/science.aad0501) |
| Cell cycle | G2/M | Ckap5 | | G2/M gene of the Tirosh et al. cell-cycle signature | Tirosh et al., 2016 (https://doi.org/10.1126/science.aad0501) |
| Cell cycle | G2/M | Cenpe | | G2/M gene of the Tirosh et al. cell-cycle signature | Tirosh et al., 2016 (https://doi.org/10.1126/science.aad0501) |
| Cell cycle | G2/M | Ctcf | | G2/M gene of the Tirosh et al. cell-cycle signature | Tirosh et al., 2016 (https://doi.org/10.1126/science.aad0501) |
| Cell cycle | G2/M | Nek2 | | G2/M gene of the Tirosh et al. cell-cycle signature | Tirosh et al., 2016 (https://doi.org/10.1126/science.aad0501) |
| Cell cycle | G2/M | G2e3 | | G2/M gene of the Tirosh et al. cell-cycle signature | Tirosh et al., 2016 (https://doi.org/10.1126/science.aad0501) |
| Cell cycle | G2/M | Gas2l3 | | G2/M gene of the Tirosh et al. cell-cycle signature | Tirosh et al., 2016 (https://doi.org/10.1126/science.aad0501) |
| Cell cycle | G2/M | Cbx5 | | G2/M gene of the Tirosh et al. cell-cycle signature | Tirosh et al., 2016 (https://doi.org/10.1126/science.aad0501) |
| Cell cycle | G2/M | Cenpa | | G2/M gene of the Tirosh et al. cell-cycle signature | Tirosh et al., 2016 (https://doi.org/10.1126/science.aad0501) |
| Ribosome biogenesis | Biogenesis machinery | Ncl | Nucleolin (current MGI symbol) | Acts in the first step of pre-rRNA processing; in mouse GO annotated only to regulation of rRNA processing | Ginisty et al., 1998 (https://doi.org/10.1093/emboj/17.5.1476) |
| Ribosome biogenesis | Biogenesis machinery | Fbl | Fibrillarin | Annotated in mouse GO to ribosome biogenesis (GO:0042254) or one of its parts, such as rRNA processing (GO:0006364) | Gene Ontology Consortium, 2023 (https://doi.org/10.1093/genetics/iyad031) |
| Ribosome biogenesis | Biogenesis machinery | Nop56 | | Annotated in mouse GO to ribosome biogenesis (GO:0042254) or one of its parts, such as rRNA processing (GO:0006364) | Gene Ontology Consortium, 2023 (https://doi.org/10.1093/genetics/iyad031) |
| Ribosome biogenesis | Biogenesis machinery | Nop58 | | Annotated in mouse GO to ribosome biogenesis (GO:0042254) or one of its parts, such as rRNA processing (GO:0006364) | Gene Ontology Consortium, 2023 (https://doi.org/10.1093/genetics/iyad031) |
| Ribosome biogenesis | Biogenesis machinery | Ddx21 | | Promotes rRNA transcription, processing and modification; no ribosome biogenesis process term in mouse GO | Calo et al., 2015 (https://doi.org/10.1038/nature13923) |
| Ribosome biogenesis | Biogenesis machinery | Gnl3 | Nucleostemin | Needed to process 32S pre-rRNA into 28S rRNA; no ribosome biogenesis process term in mouse GO | Romanova et al., 2009 (https://pmc.ncbi.nlm.nih.gov/articles/PMC2643513/) |
| Ribosome biogenesis | Biogenesis machinery | Nifk | Mki67ip | Needed for 28S and 5.8S rRNA maturation; no ribosome biogenesis process term in mouse GO | Pan et al., 2015 (https://doi.org/10.1080/15476286.2015.1017221) |
| Ribosome biogenesis | Biogenesis machinery | Bop1 | | Annotated in mouse GO to ribosome biogenesis (GO:0042254) or one of its parts, such as rRNA processing (GO:0006364) | Gene Ontology Consortium, 2023 (https://doi.org/10.1093/genetics/iyad031) |
| Ribosome biogenesis | Biogenesis machinery | Pes1 | | Annotated in mouse GO to ribosome biogenesis (GO:0042254) or one of its parts, such as rRNA processing (GO:0006364) | Gene Ontology Consortium, 2023 (https://doi.org/10.1093/genetics/iyad031) |
| Ribosome biogenesis | Biogenesis machinery | Wdr12 | | Annotated in mouse GO to ribosome biogenesis (GO:0042254) or one of its parts, such as rRNA processing (GO:0006364) | Gene Ontology Consortium, 2023 (https://doi.org/10.1093/genetics/iyad031) |
| Ribosome biogenesis | Biogenesis machinery | Rrp9 | | Annotated in mouse GO to ribosome biogenesis (GO:0042254) or one of its parts, such as rRNA processing (GO:0006364) | Gene Ontology Consortium, 2023 (https://doi.org/10.1093/genetics/iyad031) |
| Ribosome biogenesis | Biogenesis machinery | Rrs1 | | Annotated in mouse GO to ribosome biogenesis (GO:0042254) or one of its parts, such as rRNA processing (GO:0006364) | Gene Ontology Consortium, 2023 (https://doi.org/10.1093/genetics/iyad031) |
| Ribosome biogenesis | Biogenesis machinery | Nip7 | | Annotated in mouse GO to ribosome biogenesis (GO:0042254) or one of its parts, such as rRNA processing (GO:0006364) | Gene Ontology Consortium, 2023 (https://doi.org/10.1093/genetics/iyad031) |
| Ribosome biogenesis | Biogenesis machinery | Las1l | | Annotated in mouse GO to ribosome biogenesis (GO:0042254) or one of its parts, such as rRNA processing (GO:0006364) | Gene Ontology Consortium, 2023 (https://doi.org/10.1093/genetics/iyad031) |
| Ribosome biogenesis | Biogenesis machinery | Utp14a | | Annotated in mouse GO to ribosome biogenesis (GO:0042254) or one of its parts, such as rRNA processing (GO:0006364) | Gene Ontology Consortium, 2023 (https://doi.org/10.1093/genetics/iyad031) |
| Ribosome biogenesis | Biogenesis machinery | Wdr3 | | Annotated in mouse GO to ribosome biogenesis (GO:0042254) or one of its parts, such as rRNA processing (GO:0006364) | Gene Ontology Consortium, 2023 (https://doi.org/10.1093/genetics/iyad031) |
| Ribosome biogenesis | Biogenesis machinery | Npm1 | Nucleophosmin, B23 | Annotated in mouse GO to ribosome biogenesis (GO:0042254) or one of its parts, such as rRNA processing (GO:0006364) | Gene Ontology Consortium, 2023 (https://doi.org/10.1093/genetics/iyad031) |
| Ribosome biogenesis | snoRNA host gene | Gas5 | Growth arrest specific 5 | Non-coding host gene of small nucleolar RNAs (snoRNAs) | Smith and Steitz, 1998 (https://doi.org/10.1128/MCB.18.12.6897) |
| Ribosome biogenesis | snoRNA host gene | Snhg1 | | Non-coding host gene of small nucleolar RNAs (snoRNAs) | Smith and Steitz, 1998 (https://doi.org/10.1128/MCB.18.12.6897) |
| Ribosome biogenesis | snoRNA host gene | Snhg5 | | Non-coding host gene of small nucleolar RNAs (snoRNAs) | Smith and Steitz, 1998 (https://doi.org/10.1128/MCB.18.12.6897) |
| Ribosome biogenesis | snoRNA host gene | Snhg8 | | Non-coding host gene of small nucleolar RNAs (snoRNAs) | Smith and Steitz, 1998 (https://doi.org/10.1128/MCB.18.12.6897) |
| Ribosome biogenesis | Ribosomal protein (60S) | Rpl3 | | Structural protein of the large (60S) ribosomal subunit (curated) | |
| Ribosome biogenesis | Ribosomal protein (60S) | Rpl4 | | Structural protein of the large (60S) ribosomal subunit (curated) | |
| Ribosome biogenesis | Ribosomal protein (60S) | Rpl5 | | Structural protein of the large (60S) ribosomal subunit (curated) | |
| Ribosome biogenesis | Ribosomal protein (60S) | Rpl7 | | Structural protein of the large (60S) ribosomal subunit (curated) | |
| Ribosome biogenesis | Ribosomal protein (60S) | Rpl11 | | Structural protein of the large (60S) ribosomal subunit (curated) | |
| Ribosome biogenesis | Ribosomal protein (60S) | Rpl13a | | Structural protein of the large (60S) ribosomal subunit (curated) | |
| Ribosome biogenesis | Ribosomal protein (60S) | Rpl23 | | Structural protein of the large (60S) ribosomal subunit (curated) | |
| Ribosome biogenesis | Ribosomal protein (60S) | Rpl30 | | Structural protein of the large (60S) ribosomal subunit (curated) | |
| Ribosome biogenesis | Ribosomal protein (40S) | Rps3 | | Structural protein of the small (40S) ribosomal subunit (curated) | |
| Ribosome biogenesis | Ribosomal protein (40S) | Rps6 | | Structural protein of the small (40S) ribosomal subunit (curated) | |
| Ribosome biogenesis | Ribosomal protein (40S) | Rps9 | | Structural protein of the small (40S) ribosomal subunit (curated) | |
| Ribosome biogenesis | Ribosomal protein (40S) | Rps14 | | Structural protein of the small (40S) ribosomal subunit (curated) | |
| Ribosome biogenesis | Ribosomal protein (40S) | Rps19 | | Structural protein of the small (40S) ribosomal subunit (curated) | |
| Ribosome biogenesis | Ribosomal protein (40S) | Rps24 | | Structural protein of the small (40S) ribosomal subunit (curated) | |

footnote: the gene below got removed as it would not classify as any of these three groups.

| | | | | | |
|---|---|---|---|---|---|
| Unclassified | NoMO gene | Muc13 | | NoMO gene: expression negatively correlated with the HSC score in single-cell data | Wilson et al., 2015 (https://doi.org/10.1016/j.stem.2015.04.004) |

**Table S3 | Gene groups for translational stresstolerant and affected cells**

| Group | TST (production) | TSA (sensing) |
| --- | --- | --- |
| **1. Fate regulators** | Hmga2, Pbx3, Trps1, Tpt1 | Gata3, Frat2 |
| **2. Translational capacity** | Mrpl20, Rpl8, Eif3k, Btf3, Ran, Oaz1, Lsm2, Snrpa | Ago3 |
| **3. Biosynthetic demand** | Psat1, Cdk4, Cks1b, Gmnn, Cenph, Bora, Pla2g4a, Actg1, Tuba4a, Dynll1 | Jund, Cebpb, Mrpl12, Ndufb5 |
| **4. Environmental sensing** | Slc22a3 | Cd48, Cd274, Ifi27, H2-T23, Gimap6/8/1os, Lsp1, Lcp2, Dock10, Stxbp6, Afdn, Rab6b, Fgd4, Fcho2, Dync2li1 |
| **5. Uncategorised** | Tespa1, Hpf1, 5430416N02Rik, Tdrkh, Tpst2 | Klf12, Mast4, Serpinb6b, Tm6sf1, Hbb-bt, Fbxo4, Pcmtd2, Ube2e3 |

**Table S4 | Spectral flow cytometry panel**

| # | Marker | Fluorophore | Clone | Manufacturer | Cat# | RRID | Dilution |
|---|---|---|---|---|---|---|---|
| 1 | CD11c | Alexa Fluor 350 | N418 | R&D Systems | FAB69501U-100UG | AB_3652124 | 1:500 |
| 2 | uPAR (CD87) | Alexa Fluor 594 | 109801 | R&D Systems | FAB531T-100ug | AB_3650913 | 1:500 |
| 3 | CD371 (CLEC12A) | Alexa Fluor 700 | 812303R | R&D Systems | FAB2950RN-100ug | AB_3648909 | 1:500 |
| 4 | ESAM | APC | 1G8/ESAM | BioLegend | 136207 | AB_2101658 | 1:500 |
| 5 | c-Kit (CD117) | APC/Cyanine7 | 2B8 | BioLegend | 105826 | AB_1626278 | 1:500 |
| 6 | CD45 | BUV395 | 30-F11 | BD Biosciences | 564279 | AB_2651134 | 1:500 |
| 7 | FceR1a | BUV496 | MAR-1 | BD Biosciences | 751763 | AB_2875740 | 1:500 |
| 8 | CD126 (IL-6Ra) | BUV563 | D7715A7 | BD Biosciences | 741296 | AB_2870824 | 1:500 |
| 9 | CD56 | BUV615 | 809220 | BD Biosciences | 751046 | AB_2875086 | 1:500 |
| 10 | CD115 (CSF1R) | BUV661 | AFS98 | BD Biosciences | 750949 | AB_2875030 | 1:500 |
| 11 | Ly-6C | BUV737 | HK1.4.RMAB | BD Biosciences | 755201 | AB_3687608 | 1:500 |
| 12 | CD14 | BUV805 | SA14-2 | BD Biosciences | 756780 | AB_3688979 | 1:500 |
| 13 | Sca-1 (Ly-6A/E) | BV421 | D7 | BioLegend | 108128 | AB_10898327 | 1:500 |
| 14 | CD41 | BV510 | MWReg30 | BD Biosciences | 740136 | AB_2739892 | 1:500 |
| 15 | Gr-1 (Ly-6G/C) | BV605 | RB6-8C5 | BioLegend | 108440 | AB_2563311 | 1:500 |
| 16 | CD51 (integrin aV) | BV650 | RMV-7 | BD Biosciences | 740546 | AB_2870640 | 1:500 |
| 17 | CD16/32 | BV711 | 93 | BioLegend | 101337 | AB_2565637 | 1:500 |
| 18 | CD11b | BV785 | M1/70 | BioLegend | 101243 | AB_2561373 | 1:500 |
| 19 | LARRY reporter | EGFP | n/a | n/a | n/a | n/a | n/a |
| 20 | EPCR (CD201) | PE | RMEPCR1560 | STEMCELL Technologies | 60038PE | AB_3662621 | 1:500 |
| 21 | CD150 (SLAM) | PE/Cyanine7 | TC15-12F12.2 | BioLegend | 115914 | AB_439797 | 1:500 |
| 22 | CD44 | RB545 | IM7 | BD Biosciences | 756642 | AB_3688852 | 1:500 |
| 23 | IL-33Ra (ST2) | RB613 | U29-93 | BD Biosciences | 759421 | AB_3691507 | 1:500 |
| 24 | CD49a (integrin a1) | RB780 | Ha31/8 | BD Biosciences | 755334 | AB_3687737 | 1:500 |
| - | Viability | 7-AAD | n/a | Invitrogen, Thermo Fisher | A1310 | n/a | 1:1000 |

**Table S5 | Logicle transformation parameters of the spectral flow cytometry data. Values were set manually per channel.**

| # | Detector | Marker | T | M | W | A |
|---|---|---|---|---|---|---|
| 1 | AF350 | CD11c | 80000 | 5.5 | 3.25 | -3.25 |
| 2 | AF594 | uPAR | 52000 | 5 | 3.5 | -3.48 |
| 3 | AF700 | CD371 | 16000 | 4.15 | 3.25 | -3.25 |
| 4 | APC | ESAM | 120000 | 5.075 | 4.075 | -4.075 |
| 5 | APC-Cy7 | c-Kit | 47000 | 4.5 | 2.5 | -2.5 |
| 6 | BUV395 | CD45 | 244000 | 5.4 | 2 | -2 |
| 7 | BUV496 | FceR1a | 350000 | 5.5 | 3.8 | -3.8 |
| 8 | BUV563 | CD126 | 144000 | 5.2 | 3.15 | -3.15 |
| 9 | BUV615 | CD56 | 20000 | 4.2 | 3.25 | -3.25 |
| 10 | BUV661 | CD115 | 300000 | 5.3 | 3.4 | -3.4 |
| 11 | BUV737 | Ly-6C | 526000 | 5.4 | 3.4 | -3.4 |
| 12 | BUV805 | CD14 | 95000 | 5 | 2.85 | -2.82 |
| 13 | BV421 | Sca-1 | 362000 | 5.4 | 3.15 | -3.15 |
| 14 | BV510 | CD41 | 1100000 | 7.4 | 4 | -4 |
| 15 | BV605 | Gr-1 | 68000 | 4.8 | 3.1 | -3.1 |
| 16 | BV650 | CD51 | 16000 | 4.7 | 3.15 | -3.15 |
| 17 | BV711 | CD16/32 | 100000 | 5 | 3.1 | -3.1 |
| 18 | BV785 | CD11b | 188000 | 5.2 | 2.4 | -2.4 |
| 19 | GFP | LARRY | 1000000 | 6 | 3 | -3 |
| 20 | PE | EPCR | 60000 | 5.05 | 3.4 | -3.4 |
| 21 | PE-Cy7 | CD150 | 66000 | 4.7 | 3 | -3 |
| 22 | RB545 | CD44 | 150000 | 5 | 2 | -2 |
| 23 | RB613 | IL-33Ra | 59000 | 4.5 | 2 | -2 |
| 24 | RB780 | CD49a | 3600 | 3.25 | 2.25 | -2.25 |

footnote:
W was set empirically per channel to place the negative population around $<0.1$ and is not constrained to $M/2$ in this implementation.
T, top of scale. M, number of decades. W, number of decades of linearization. A, number of additional negative decades displayed.

| Primer name | i5 | i7 |
| --- | --- | --- |
| Larry_cDNA_SITTA1 | AATGATACGGCGACCACCGAGATCTACACAGTGTTACCTACACTCTTTCCCTACACGACGCTCTTCCGATCT | CAAGCAGAAGACGGCATACGAGATCGCATGTTACGTGACTGGAGTTCAGACGTGTGCTCTTCCGATCTACCGTTGCTAGGAGAGACCATATG |
| Larry_cDNA_SITTA2 | AATGATACGGCGACCACCGAGATCTACACGCCAACCCTGACACTCTTTCCCTACACGACGCTCTTCCGATCT | CAAGCAGAAGACGGCATACGAGATTTTGATCCACGTGACTGGAGTTCAGACGTGTGCTCTTCCGATCTACCGTTGCTAGGAGAGACCATATG |
| Larry_cDNA_SITTA3 | AATGATACGGCGACCACCGAGATCTACACTTAGACTGATACACTCTTTCCCTACACGACGCTCTTCCGATCT | CAAGCAGAAGACGGCATACGAGATTTTCGTAGTGGTGACTGGAGTTCAGACGTGTGCTCTTCCGATCTACCGTTGCTAGGAGAGACCATATG |
| Larry_cDNA_SITTA4 | AATGATACGGCGACCACCGAGATCTACACTATCTTCATCACACTCTTTCCCTACACGACGCTCTTCCGATCT | CAAGCAGAAGACGGCATACGAGATCTCGCTAGAGGTGACTGGAGTTCAGACGTGTGCTCTTCCGATCTACCGTTGCTAGGAGAGACCATATG |
| Larry_cDNA_SITTA5 | AATGATACGGCGACCACCGAGATCTACACGAGCATCTATACACTCTTTCCCTACACGACGCTCTTCCGATCT | CAAGCAGAAGACGGCATACGAGATACAGGGCTACGTGACTGGAGTTCAGACGTGTGCTCTTCCGATCTACCGTTGCTAGGAGAGACCATATG |
| Larry_cDNA_SITTA6 | AATGATACGGCGACCACCGAGATCTACACCCCTAACTTCACACTCTTTCCCTACACGACGCTCTTCCGATCT | CAAGCAGAAGACGGCATACGAGATTCACGCGTTAGTGACTGGAGTTCAGACGTGTGCTCTTCCGATCTACCGTTGCTAGGAGAGACCATATG |
| Larry_cDNA_SITTA7 | AATGATACGGCGACCACCGAGATCTACACTACTACCTTTACACTCTTTCCCTACACGACGCTCTTCCGATCT | CAAGCAGAAGACGGCATACGAGATACCCTTGGGAGTGACTGGAGTTCAGACGTGTGCTCTTCCGATCTACCGTTGCTAGGAGAGACCATATG |
| Larry_cDNA_SITTA8 | AATGATACGGCGACCACCGAGATCTACACGAACTTGGAGACACTCTTTCCCTACACGACGCTCTTCCGATCT | CAAGCAGAAGACGGCATACGAGATGTATACTTCGGTGACTGGAGTTCAGACGTGTGCTCTTCCGATCTACCGTTGCTAGGAGAGACCATATG |
| Larry_cDNA_SITTA9 | AATGATACGGCGACCACCGAGATCTACACTTCCTGTTACACACTCTTTCCCTACACGACGCTCTTCCGATCT | CAAGCAGAAGACGGCATACGAGATCTCTCCACTTGTGACTGGAGTTCAGACGTGTGCTCTTCCGATCTACCGTTGCTAGGAGAGACCATATG |
| Larry_cDNA_SITTA10 | AATGATACGGCGACCACCGAGATCTACACATGGTCTAAAACACTCTTTCCCTACACGACGCTCTTCCGATCT | CAAGCAGAAGACGGCATACGAGATGCATGTCACGGTGACTGGAGTTCAGACGTGTGCTCTTCCGATCTACCGTTGCTAGGAGAGACCATATG |
| Larry_cDNA_SITTA11 | AATGATACGGCGACCACCGAGATCTACACGATTCGAGGAACACTCTTTCCCTACACGACGCTCTTCCGATCT | CAAGCAGAAGACGGCATACGAGATTTGGGTTCCGGTGACTGGAGTTCAGACGTGTGCTCTTCCGATCTACCGTTGCTAGGAGAGACCATATG |
| Larry_cDNA_SITTA12 | AATGATACGGCGACCACCGAGATCTACACGACTGTCAATACACTCTTTCCCTACACGACGCTCTTCCGATCT | CAAGCAGAAGACGGCATACGAGATTGGTGCGGTGGTGACTGGAGTTCAGACGTGTGCTCTTCCGATCTACCGTTGCTAGGAGAGACCATATG |
| Larry_cDNA_SITTB1 | AATGATACGGCGACCACCGAGATCTACACACAGTTCGTTACACTCTTTCCCTACACGACGCTCTTCCGATCT | CAAGCAGAAGACGGCATACGAGATTAGTTACTGTGTGACTGGAGTTCAGACGTGTGCTCTTCCGATCTACCGTTGCTAGGAGAGACCATATG |
| Larry_cDNA_SITTB2 | AATGATACGGCGACCACCGAGATCTACACCGGGAGAGTCACACTCTTTCCCTACACGACGCTCTTCCGATCT | CAAGCAGAAGACGGCATACGAGATAAATGGTAGAGTGACTGGAGTTCAGACGTGTGCTCTTCCGATCTACCGTTGCTAGGAGAGACCATATG |
| Larry_cDNA_SITTB3 | AATGATACGGCGACCACCGAGATCTACACGTTCGTCACAACACTCTTTCCCTACACGACGCTCTTCCGATCT | CAAGCAGAAGACGGCATACGAGATATTCACCGTGGTGACTGGAGTTCAGACGTGTGCTCTTCCGATCTACCGTTGCTAGGAGAGACCATATG |
| Larry_cDNA_SITTB4 | AATGATACGGCGACCACCGAGATCTACACCTAGTGTGGTACACTCTTTCCCTACACGACGCTCTTCCGATCT | CAAGCAGAAGACGGCATACGAGATTTTCGTCTACGTGACTGGAGTTCAGACGTGTGCTCTTCCGATCTACCGTTGCTAGGAGAGACCATATG |
| Larry_cDNA_SITTB5 | AATGATACGGCGACCACCGAGATCTACACCCGATGGTCTACACTCTTTCCCTACACGACGCTCTTCCGATCT | CAAGCAGAAGACGGCATACGAGATGTAGAGCCGAGTGACTGGAGTTCAGACGTGTGCTCTTCCGATCTACCGTTGCTAGGAGAGACCATATG |
| Larry_cDNA_SITTB6 | AATGATACGGCGACCACCGAGATCTACACTACGTAATGCACACTCTTTCCCTACACGACGCTCTTCCGATCT | CAAGCAGAAGACGGCATACGAGATTCATGGCATTGTGACTGGAGTTCAGACGTGTGCTCTTCCGATCTACCGTTGCTAGGAGAGACCATATG |
| Larry_cDNA_SITTB7 | AATGATACGGCGACCACCGAGATCTACACCCAACGATTTACACTCTTTCCCTACACGACGCTCTTCCGATCT | CAAGCAGAAGACGGCATACGAGATTACCGAAGGCGTGACTGGAGTTCAGACGTGTGCTCTTCCGATCTACCGTTGCTAGGAGAGACCATATG |
| Larry_cDNA_SITTB8 | AATGATACGGCGACCACCGAGATCTACACTATGCGTGAAACACTCTTTCCCTACACGACGCTCTTCCGATCT | CAAGCAGAAGACGGCATACGAGATTTCTCAGTGCGTGACTGGAGTTCAGACGTGTGCTCTTCCGATCTACCGTTGCTAGGAGAGACCATATG |
| Larry_cDNA_SITTB9 | AATGATACGGCGACCACCGAGATCTACACCAGGTAAGTGACACTCTTTCCCTACACGACGCTCTTCCGATCT | CAAGCAGAAGACGGCATACGAGATTGCCTCAATAGTGACTGGAGTTCAGACGTGTGCTCTTCCGATCTACCGTTGCTAGGAGAGACCATATG |
| Larry_cDNA_SITTB10 | AATGATACGGCGACCACCGAGATCTACACAATCGTCTAGACACTCTTTCCCTACACGACGCTCTTCCGATCT | CAAGCAGAAGACGGCATACGAGATTCCATCGGGCGTGACTGGAGTTCAGACGTGTGCTCTTCCGATCTACCGTTGCTAGGAGAGACCATATG |
| Larry_cDNA_SITTB11 | AATGATACGGCGACCACCGAGATCTACACTGACCTCTAGACACTCTTTCCCTACACGACGCTCTTCCGATCT | CAAGCAGAAGACGGCATACGAGATGCAAGTAAGAGTGACTGGAGTTCAGACGTGTGCTCTTCCGATCTACCGTTGCTAGGAGAGACCATATG |
| Larry_cDNA_SITTB12 | AATGATACGGCGACCACCGAGATCTACACTAGGTCACTCACACTCTTTCCCTACACGACGCTCTTCCGATCT | CAAGCAGAAGACGGCATACGAGATGCCCTTGACGGTGACTGGAGTTCAGACGTGTGCTCTTCCGATCTACCGTTGCTAGGAGAGACCATATG |
