## Supplementary figures and images for "Translation Stress Tolerance Shapes Haematopoietic Stem Cell Clonal Fitness"

### Supplemental Figures

#### Figure S1

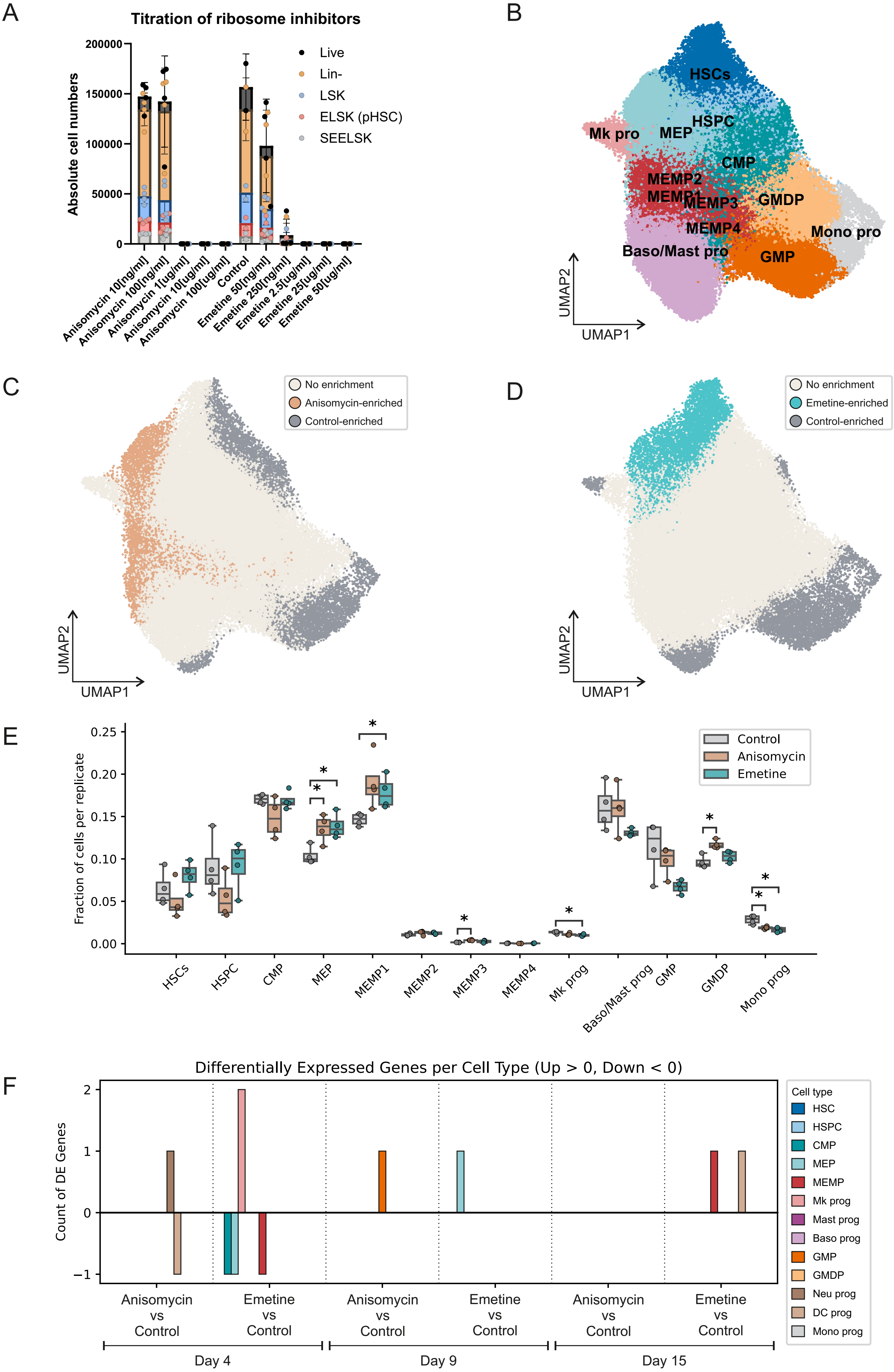


A
Titration of ribosome inhibitors
Absolute cell numbers
200000
150000
100000
50000
0
Live
Lin-
LSK
ELSK (pHSC)
SEELSK
Anisomycin 10[ng/ml]
Anisomycin 100[ng/ml]
Anisomycin 1[ug/ml]
Anisomycin 10[ug/ml]
Anisomycin 100[ug/ml]
Control
Emetine 50[ng/ml]
Emetine 250[ng/ml]
Emetine 2.5[ug/ml]
Emetine 25[ug/ml]
Emetine 50[ug/ml]

B
HSCs
HSPC
MEP
Mk pro
CMP
MEMP2
MEMP1
MEMP3
GMDP
MEMP4
Mono pro
Baso/Mast pro
GMP
UMAP2
UMAP1

C
No enrichment
Anisomycin-enriched
Control-enriched
UMAP2
UMAP1

D
No enrichment
Emetine-enriched
Control-enriched
UMAP2
UMAP1

E
Fraction of cells per replicate
0.25
0.20
0.15
0.10
0.05
0.00
Control
Anisomycin
Emetine
HSCs
HSPC
CMP
MEP
MEMP1
MEMP2
MEMP3
MEMP4
Mk prog
Baso/Mast prog
GMP
GMDP
Mono prog
* * * * * * * *

F
Differentially Expressed Genes per Cell Type (Up > 0, Down < 0)
Count of DE Genes
2
1
0
−1
Anisomycin vs Control
Emetine vs Control
Anisomycin vs Control
Emetine vs Control
Anisomycin vs Control
Emetine vs Control
Day 4
Day 9
Day 15
Cell type
HSC
HSPC
CMP
MEP
MEMP
Mk prog
Mast prog
Baso prog
GMP
GMDP
Neu prog
DC prog
Mono prog

#### Figure S1

## G

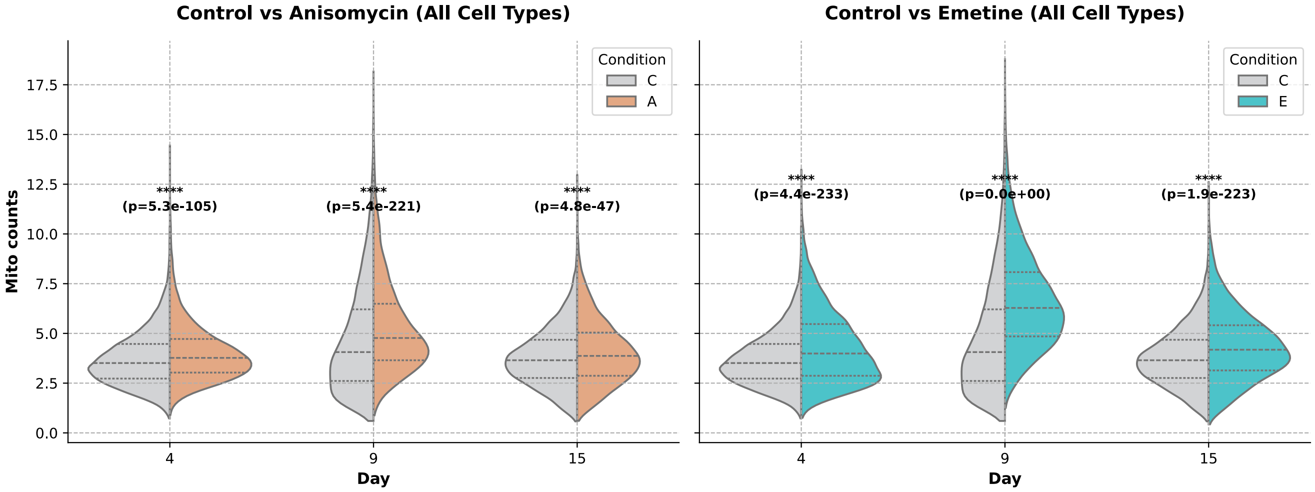

Control vs Anisomycin (All Cell Types)
Condition
C
A
Mito counts
17.5
15.0
12.5
10.0
7.5
5.0
2.5
0.0
****
(p=5.3e-105)
****
(p=5.4e-221)
****
(p=4.8e-47)
4
9
15
Day
Control vs Emetine (All Cell Types)
Condition
C
E
****
(p=4.4e-233)
****
(p=0.0e+00)
****
(p=1.9e-223)
4
9
15
Day

#### Figure S2

**A**

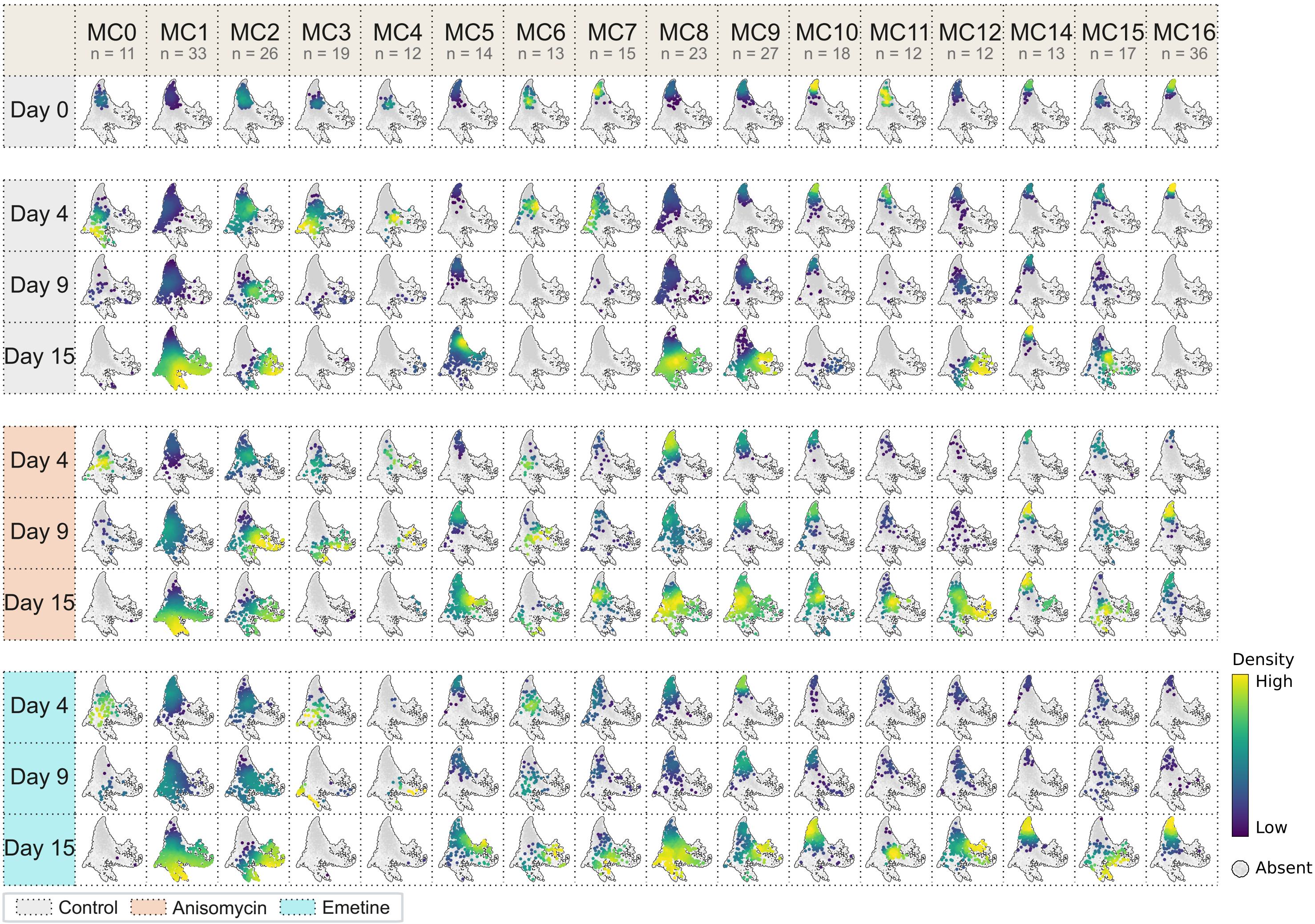


MC0 n = 11
MC1 n = 33
MC2 n = 26
MC3 n = 19
MC4 n = 12
MC5 n = 14
MC6 n = 13
MC7 n = 15
MC8 n = 23
MC9 n = 27
MC10 n = 18
MC11 n = 12
MC12 n = 12
MC14 n = 13
MC15 n = 17
MC16 n = 36
Day 0
Day 4
Day 9
Day 15
Day 4
Day 9
Day 15
Day 4
Day 9
Day 15
Density
High
Low
Absent
Control
Anisomycin
Emetine


**B**

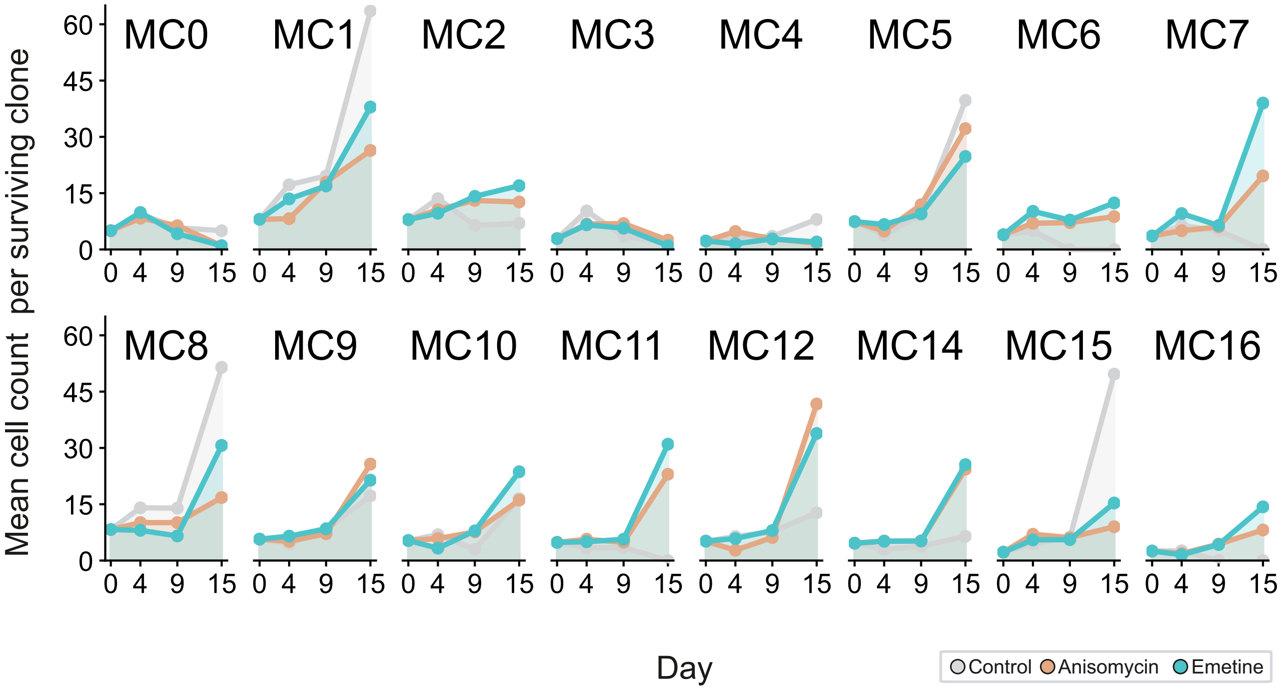


Mean cell count per surviving clone
60
45
30
15
0
MC0
MC1
MC2
MC3
MC4
MC5
MC6
MC7
0 4 9 15
0 4 9 15
0 4 9 15
0 4 9 15
0 4 9 15
0 4 9 15
0 4 9 15
0 4 9 15
60
45
30
15
0
MC8
MC9
MC10
MC11
MC12
MC14
MC15
MC16
0 4 9 15
0 4 9 15
0 4 9 15
0 4 9 15
0 4 9 15
0 4 9 15
0 4 9 15
0 4 9 15
Day
Control
Anisomycin
Emetine

#### Figure S3

## A

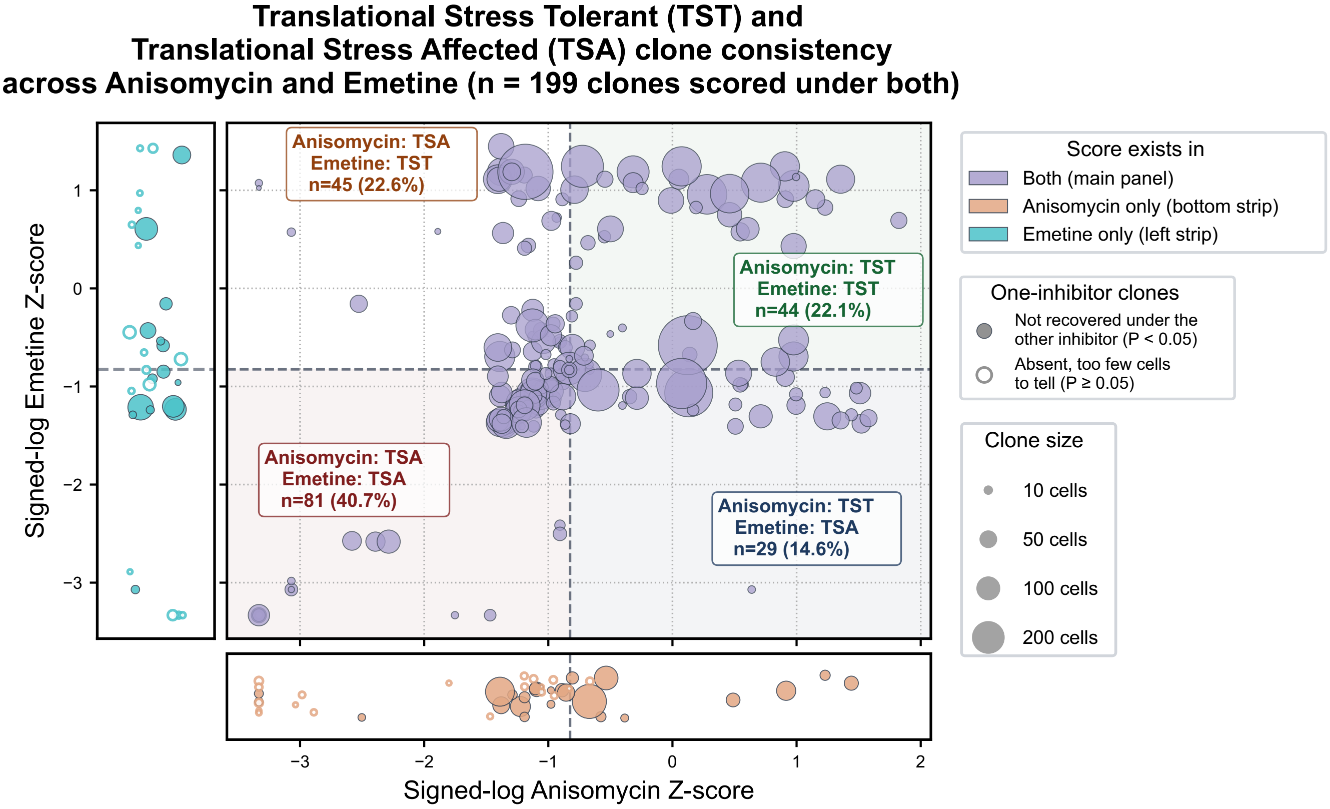


Translational Stress Tolerant (TST) and
Translational Stress Affected (TSA) clone consistency
across Anisomycin and Emetine (n = 199 clones scored under both)
Signed-log Emetine Z-score
1
0
−1
−2
−3
Anisomycin: TSA
Emetine: TST
n=45 (22.6%)
Anisomycin: TST
Emetine: TST
n=44 (22.1%)
Anisomycin: TSA
Emetine: TSA
n=81 (40.7%)
Anisomycin: TST
Emetine: TSA
n=29 (14.6%)
−3
−2
−1
0
1
2
Signed-log Anisomycin Z-score
Score exists in
Both (main panel)
Anisomycin only (bottom strip)
Emetine only (left strip)
One-inhibitor clones
Not recovered under the other inhibitor (P < 0.05)
Absent, too few cells to tell (P ≥ 0.05)
Clone size
10 cells
50 cells
100 cells
200 cells

#### Figure S4

A

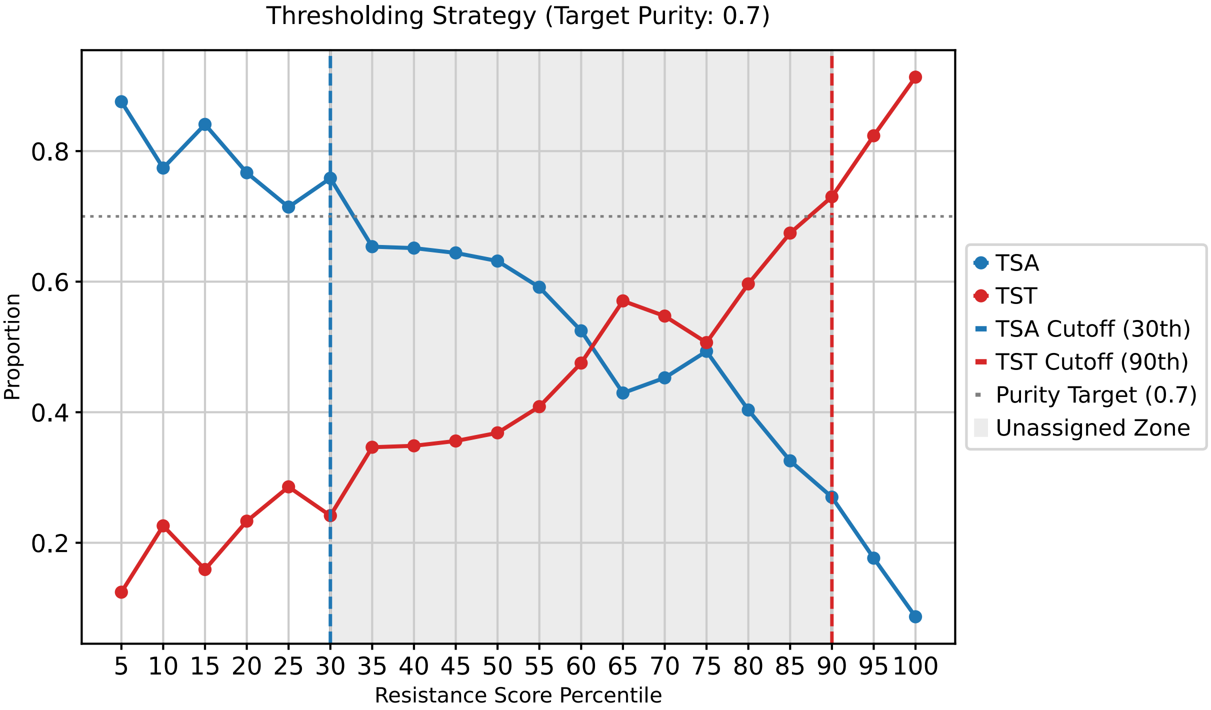

Thresholding Strategy (Target Purity: 0.7)
Proportion
0.8
0.6
0.4
0.2
5 10 15 20 25 30 35 40 45 50 55 60 65 70 75 80 85 90 95 100
Resistance Score Percentile
TSA
TST
TSA Cutoff (30th)
TST Cutoff (90th)
Purity Target (0.7)
Unassigned Zone


B

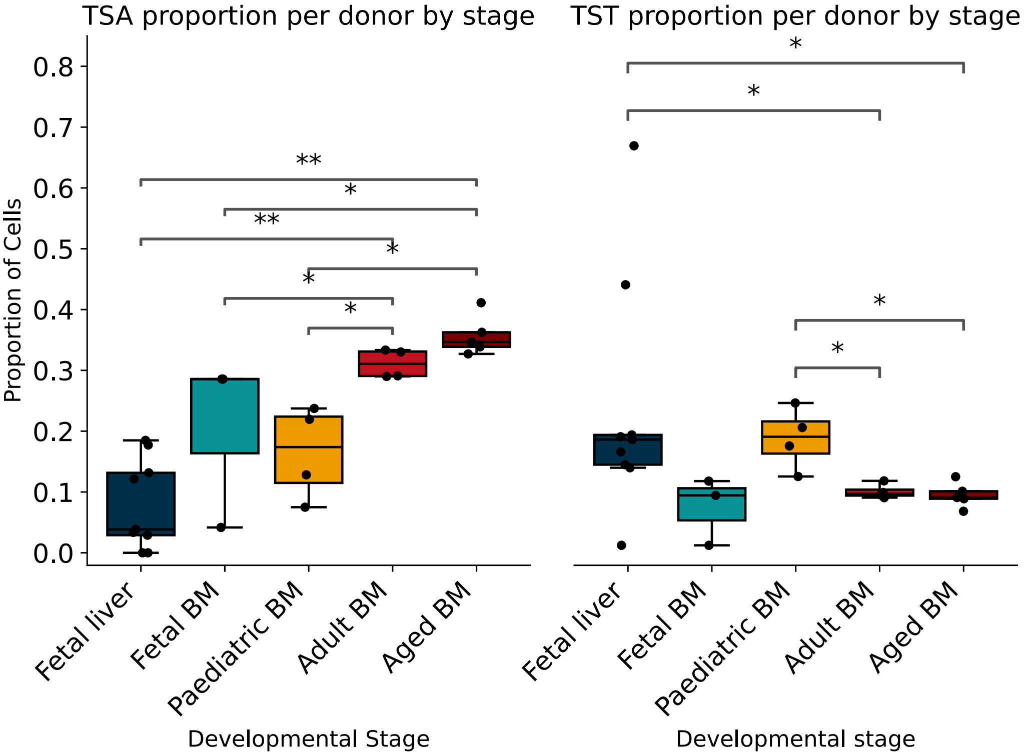

TSA proportion per donor by stage
Proportion of Cells
0.8
0.7
0.6
0.5
0.4
0.3
0.2
0.1
0.0
**
*
**
*
*
*
Fetal liver
Fetal BM
Paediatric BM
Adult BM
Aged BM
Developmental Stage
TST proportion per donor by stage
*
*
*
*
Fetal liver
Fetal BM
Paediatric BM
Adult BM
Aged BM
Developmental stage

#### Figure S5

A.

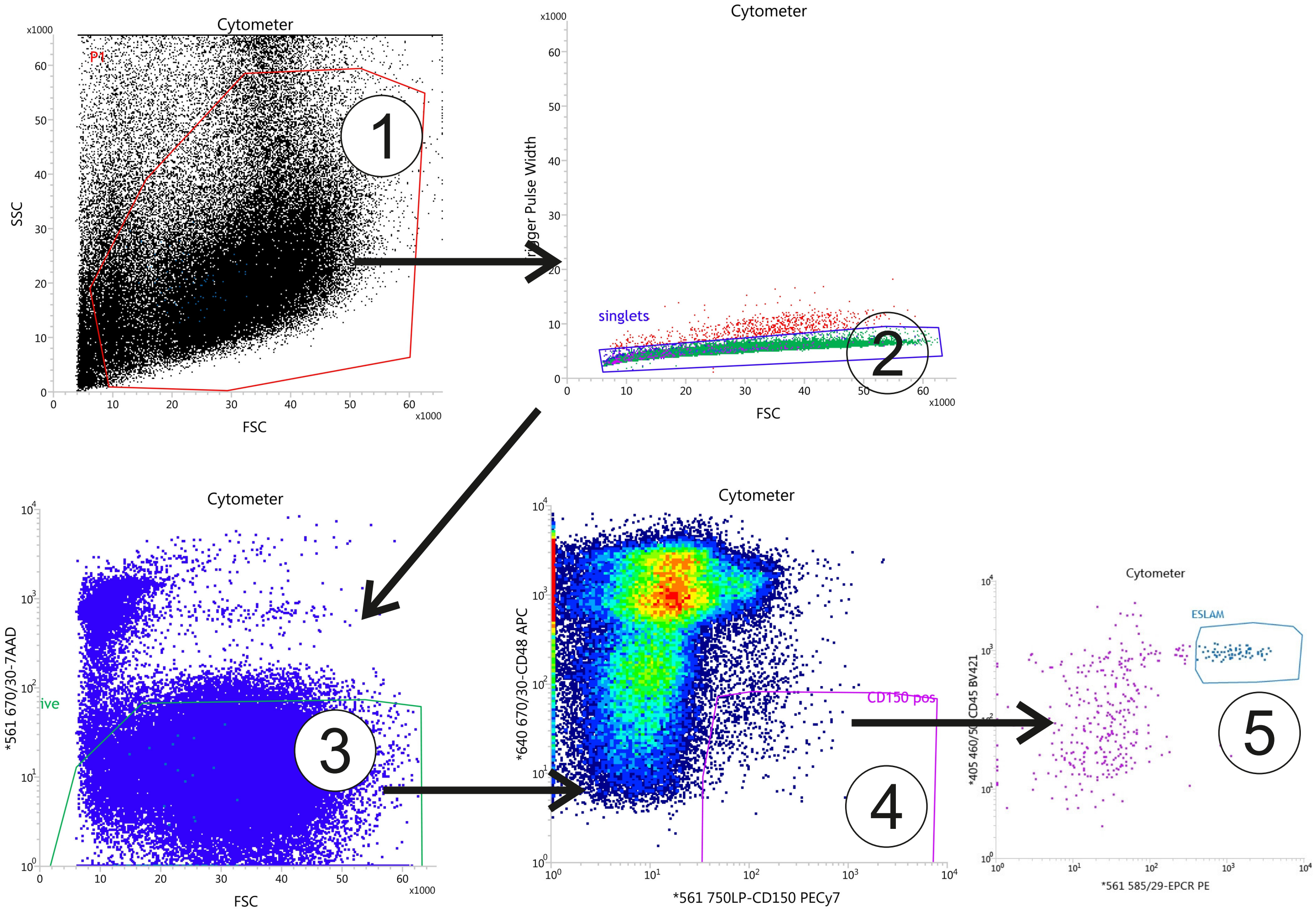

Cytometer
x1000
P1
SSC
FSC
x1000
0 10 20 30 40 50 60
1
Cytometer
x1000
rigger Pulse Width
singlets
FSC
x1000
0 10 20 30 40 50 60
2
Cytometer
*561 670/30-7AAD
ive
FSC
x1000
0 10 20 30 40 50 60
$10^0$ $10^1$ $10^2$ $10^3$ $10^4$
3
Cytometer
*640 670/30-CD48 APC
CD150 pos
*561 750LP-CD150 PECy7
$10^0$ $10^1$ $10^2$ $10^3$ $10^4$
4
Cytometer
*405 460/50-CD45 BV421
ESLAM
*561 585/29-EPCR PE
$10^0$ $10^1$ $10^2$ $10^3$ $10^4$
5


B.

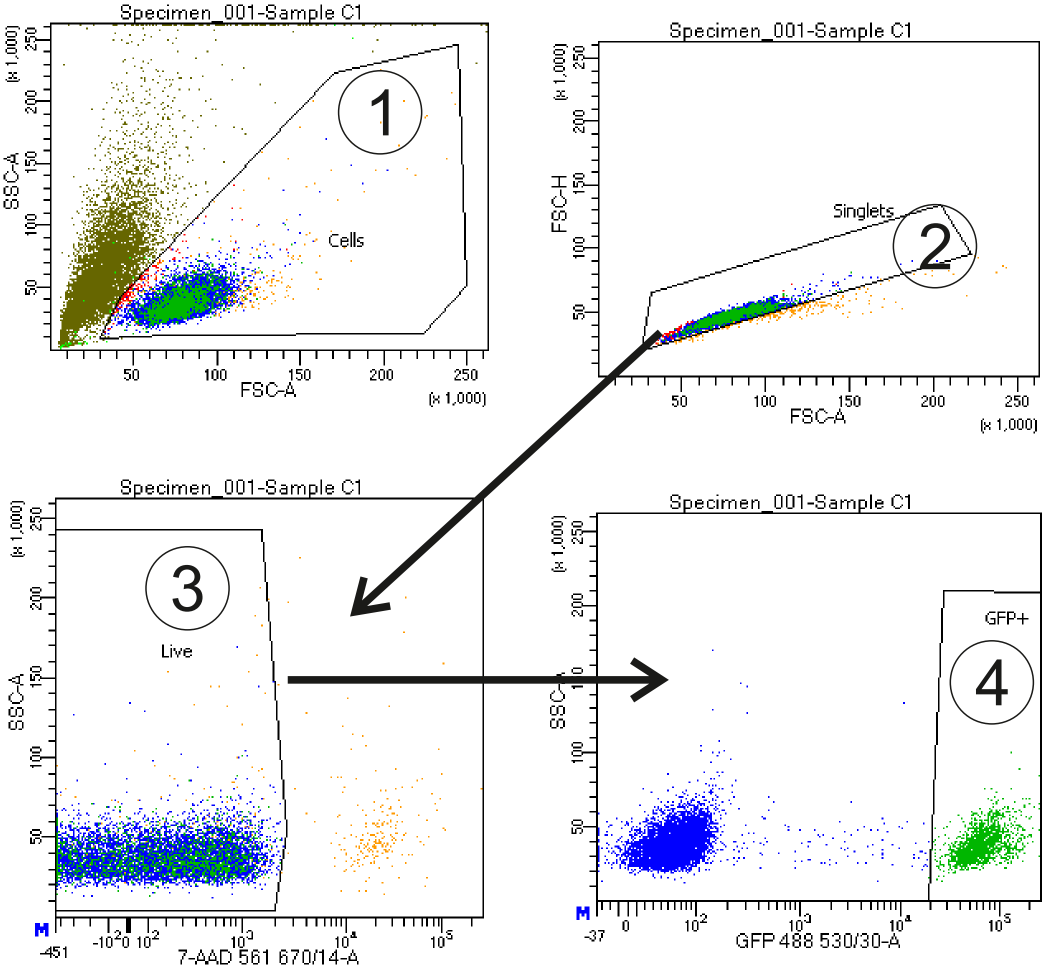

Specimen_001-Sample C1
SSC-A
(x 1,000)
50 100 150 200 250
Cells
FSC-A
(x 1,000)
50 100 150 200 250
1
Specimen_001-Sample C1
FSC-H
(x 1,000)
50 100 150 200 250
Singlets
FSC-A
(x 1,000)
50 100 150 200 250
2
Specimen_001-Sample C1
SSC-A
(x 1,000)
50 100 150 200 250
Live
M
-451
$-10^2$ 0 $10^2$ $10^3$ $10^4$ $10^5$
7-AAD 561 670/14-A
3
Specimen_001-Sample C1
SSC-A
(x 1,000)
50 100 150 200 250
GFP+
M
-37
0 $10^2$ $10^3$ $10^4$ $10^5$
GFP 488 530/30-A
4

#### Figure S5

C.

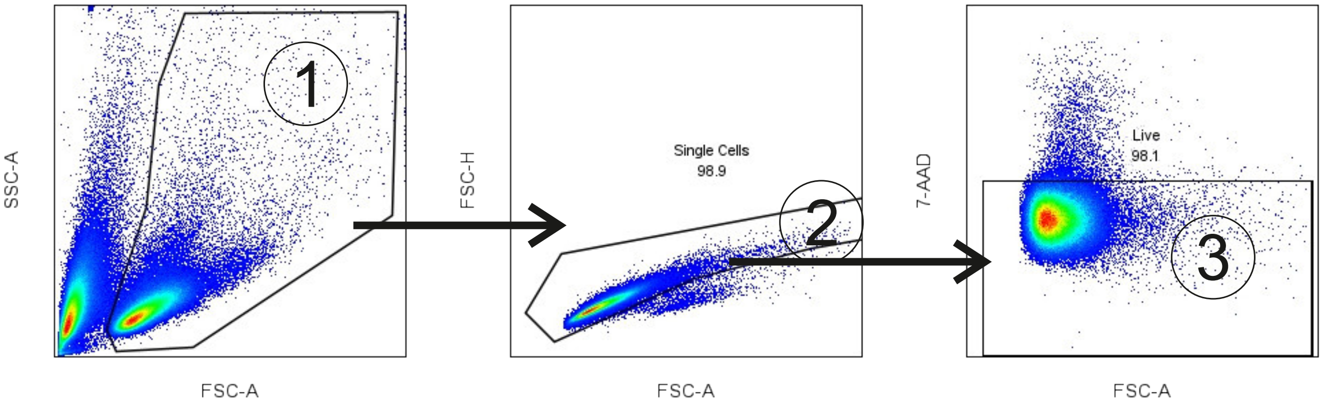
